# Temporally Dissociated Neuronal Addition and Astrocyte Population Expansion Drive Regeneration of an Adult Sensorimotor Circuit

**DOI:** 10.64898/2026.12.15.774360

**Authors:** Mackenzie R. Yates, William C. Tucker, Margaret H. Downes, Elizabeth A. Scalzi, Colleen S. Mullins, Allyssa K. Cochrane, Rachael A. Hu, Tracy A. Larson

## Abstract

Mammalian brain repair efforts focus on stimulating neural progenitors to produce new neurons, yet most die before integrating. This approach assumes regeneration reverses degeneration, which remains untested across a complete cycle of natural degeneration and regeneration. In seasonally breeding songbirds, the song nucleus HVC loses and regains 50,000 neurons annually, alongside singing changes. Mirroring a previous degeneration study, we characterized 28 days of regeneration in Gambel’s white-crowned sparrows (*Zonotrichia leucophrys gambelii)*. Neuron and astrocyte numbers peaked above breeding levels at 14 days and declined to homeostatic breeding levels by 28 days. Most new HVC neurons were born before breeding conditions began, and progenitor proliferation was unchanged, indicating environmental and hormonal cues drive regeneration by promoting survival of preexisting new neurons. In contrast, new astrocytes were born primarily during the first week of breeding conditions, suggesting a shift in fate specification or progenitor source. Singing improved with HVC volume and cell number and persisted as excess cells were culled. Our data provide a complete view of the degeneration-regeneration cycle and suggest that restoring circuits and behavior requires not maximal neuron production, but survival of pre-existing adult-born neurons, coordinated glial recruitment, and subsequent circuit refinement.

**Media Summary:** Strategies to repair the injured brain have focused on generating new neurons, yet most die before functionally integrating. Seasonally breeding songbirds offer a natural model of repair: each year, the song nucleus HVC loses and restores tens of thousands of neurons. We show that rather than increasing proliferation, HVC rebuilds by supporting the survival of neurons born weeks earlier, recruiting astrocytes, and then pruning the transient surplus. This sequence parallels improvements in song. Our findings suggest that restoring damaged circuits and behavior may depend less on how many neurons are produced than on whether they survive alongside coordinated glial support.

## Introduction

Highly neurogenic vertebrate brains maintain circuit integrity through a dynamic balance between neuronal death and the addition of new neurons and glial cells. When injury, pharmacological insult, or natural physiological change disrupts this balance, neural progenitor cells (NPCs) can respond with increased proliferation [1, 2]. Most of what is known about so-called reactive neurogenesis [3] comes from injury models [4], in which loss and replacement are typically treated as one sequence of death driving regeneration. This framing assumes that the signals regulating circuit loss also govern regrowth, expressed in opposite degree and acting in reverse order. As a result, repair strategies have focused on increasing neuron production, either by stimulating NPC proliferation with growth factors [5] or by converting resident glia into neurons [6], but see [7]. Production, however, may not be the limiting step.

After stroke in rats, new neurons migrated into the damaged striatum, yet about 80% died within two weeks of birth, and roughly one-quarter of the survivors were likely born before the stroke [8]. Survival of existing new cells, not generation of more, may therefore limit regeneration.

Whether this reciprocity holds in a circuit that naturally and repeatedly degenerates and regenerates in adulthood, and whether it holds equally from environmental cues to physiological, tissue, cellular, and molecular events, has not been tested.

The song control system of seasonally breeding songbirds offers a behaviorally relevant model for testing whether degeneration and regeneration diverge more at lower levels of biological organization. In Gambel’s white-crowned sparrows (*Zonotrichia leucophrys gambelii*), the sensorimotor nucleus HVC (proper name; [9]) gains and loses around 50,000 neurons each year between non-breeding and breeding conditions [2, 10, 11] and breeding birds sing higher quality song more often [12] (**Figure 1A&B**). Degeneration during transition from breeding to non-breeding conditions is well characterized from the environmental triggers to the cellular and molecular events [2, 13]. After withdrawal of long days and testosterone, HVC and its target, the robust nucleus of the arcopallium (RA), rapidly degenerate [11]. Tens of thousands of neurons are lost in HVC within two days, and NPC proliferation in the adjacent ventricular zone (VZ) increases shortly afterward [2, 11]. This response depends on the caspase-mediated death signal [2, 14], is regulated in part by microglial activation [15], and results in song that is less stereotyped and less frequent [2].

**Figure 1.**
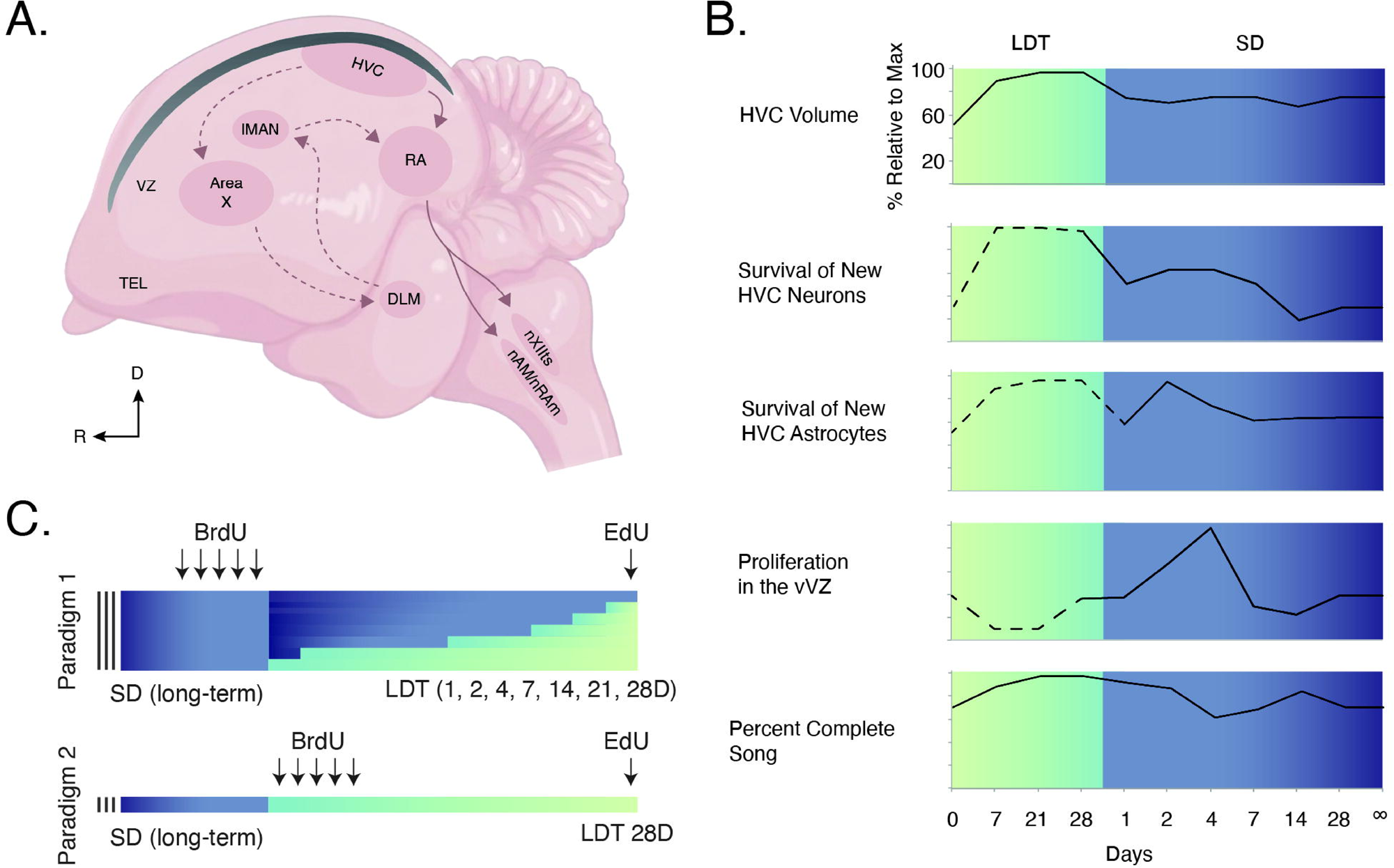
The avian song control system and experimental design. A) Schematic illustrating the major projections within the song control circuits. Solid arrows indicate the song production pathway; dashed arrows indicate the anterior forebrain pathway. Note the VZ directly dorsal to HVC. Abbreviations: lMAN, lateral subdivision of the magnocellular nucleus of the anterior nidopallium; DLM, dorsolateral division of the medial thalamus; nXIIts, tracheosyringeal portion of the hypoglossal nucleus; nAM, nucleus ambiguus; nRAm, nucleus retroambigualis; TEL, telencephalon; VZ, ventricular zone. B) Summary of the known morphological and behavioral changes in Gambel’s white-crowned sparrows during breeding (LDT; green background) and nonbreeding (SD; blue background) conditions and the transitions between them. Each property is presented as a percentage of its maximum value across seasonal conditions. Solid lines represent existing data; dashed lines represent predicted values. C) Experimental design. Paradigm 1: birds held in long-term SD received BrdU and were then transferred after varying period into LDT for a total of 28 days. Paradigm 2: birds held in long-term SD were transferred to LDT and then received BrdU before tissue harvest 28 days later. In both paradigms, birds received a single injection of EdU two hours before tissue harvest.

Growth, by contrast, has been characterized mainly by its hormonal triggers and time course, not its cellular source and dynamics. Long days and elevated testosterone induce rapid, sequential growth: HVC adds roughly 50,000 neurons and approaches maximal volume within a week, whereas RA (**Figure 1A**) grows more slowly [10]. Gene expression in HVC and RA are unique to each stage of growth and regression [13, 16], suggesting that each phase engages distinct molecular programs and possibly distinct cellular dynamics.

To test whether degeneration and regeneration act as reciprocal processes across levels of biological organization, we characterized song circuit growth using a design that mirrors the degeneration paradigm of Larson et al. (2014), enabling direct comparison across a complete natural cycle of degeneration and regeneration. Over 28 days after transition into breeding conditions, we tracked HVC and RA volume, the birth and survival of neurons and astrocytes, and song behavior at fine temporal resolution. Broad tissue and cellular changes matched prior reports, but at finer resolution volumetric and cell population changes were much more dynamic than anticipated.

## Methods

### Animals

Adult male Gambel’s white-crowned sparrows (*Zonotrichia leucophrys gambelii*) were collected in eastern Washington during their pre-breeding or post-breeding season migration between 2014 and 2017. The minimum ages of birds were estimated by plumage coloration upon capture: at least 14 months for adults (white and black crown) or at least 2 months for juveniles (white and brown crown). Before the onset of experiments, all birds were housed in indoor group aviaries exposed to short day photoperiods (8 h light, 16 h dark) for a minimum of 8 weeks to ensure that the song and reproductive systems had regressed and would be sensitive to the stimulatory effects of breeding conditions. All experiments followed NIH animal use guidelines and were approved by the University of Virginia Institutional Animal Care and Use Committee (Protocol #4286).

### Experimental methods

To examine the addition and survival of newborn neurons and astrocytes in HVC during seasonal regeneration of the song control circuit, birds housed in short day photoperiods (SD; 8 h light, 16 h dark) were injected intramuscularly with BrdU (15 mg/ml in 0.09% NaCl and 0.012 M NaOH; Sigma-Aldrich) at a dose of 50 mg/kg once daily between six and eight hours after lights-on for 5 days. Two days following the final BrdU injection, one group of birds (n=12) was implanted subcutaneously above the scapula with an empty 9 mm SILASTIC capsule (1.47 mm inner diameter, 1.96 mm outer diameter; DOW) and remained housed in SD conditions.

After varying numbers of days, another seven groups of birds were implanted with a 9mm SILASTIC capsule filled with crystalline testosterone (T; Sigma-Aldrich) and transferred to long day photoperiods (LD; 20 h light, 4 h dark; LDT), which together mimic breeding season conditions [2, 10]. The duration of SD exposure following BrdU injections varied such that birds were housed in LDT for the following number of days before tissue collection: 1 (n=13), 2(n=11), 4(n=10), 7(n=10), 14(n=10), 21(n=11), or 28 (n=12) days. With this labeling paradigm (Paradigm 1; **Figure 1C**), BrdU labels the population of neuroblasts and non-neuronal cells born prior to the initiation of breeding conditions, permitting assessment of whether cells born during the nonbreeding phase survive and are incorporated into HVC during circuit regeneration.

To label neuroblasts and non-neuronal cells born at the onset of breeding conditions, an additional group of birds were transitioned from long-term SD directly to LDT without preceding BrdU injections (n=10; Paradigm 2; **Figure 1C**). Between one and five days into LDT birds received daily BrdU injections as described above and remained in LDT for a total of 28 days.

Two hours prior to tissue collection, all birds from both experimental paradigms received an intraperitoneal injection of 5-ethynyl-2′-deoxyuridine (EdU; 50 mM in 15% DMSO and 0.7% saline, 40.8 mg/kg, 12.3 mg/ml, Invitrogen) to label recent proliferation of neural progenitor and stem cells.

### Song recording and analysis

To analyze singing behavior, all birds were housed individually in sound isolation chambers (Industrial Acoustics AC-1) for the duration of the experiment. Using in-house Python-based software (developed by J. Burt), vocalizations were continuously recorded throughout the experiment. To encourage singing, we provided each bird with a mirror and played a 5-minute playback recording of Gambel’s white-crowned sparrow song every 15 minutes as in Larson et al., 2014.

To quantify song rate, all songs sung by all birds successfully recorded across the full experiment were counted for each day of the experiment. The average number of songs per day was obtained by averaging the number for a given day across all birds (**SI Table 4**). To measure spectral features of song, we randomly selected 30 songs from the day prior to the days of tissue harvest and measured the following using Raven Pro (Cornell Lab of Ornithology, v1.4): Agg Entropy (bits) Avg Entropy (bits) Avg Power (dB) Delta Freq (Hz) Delta Time (s) Energy (dB) High Freq (Hz) Low Freq (Hz) Max Entropy (bits) Max Freq (Hz) Max Power (dB) Min Entropy (bits) Peak Power (dB). The day prior was chosen so that the 30 random songs represented songs from a full day of singing (**SI Table 5**).

### Blood draw and hormone analysis

Blood samples were obtained from birds to measure circulating testosterone concentrations. Upon tissue harvesting, we collected 250 µl of blood from the jugular vein into heparinized collection tubes, immediately centrifuged the tubes, and stored the plasma at -80°C until assay. Using a Testosterone Enzyme Immunoassay kit (Enzo Life Sciences), we measured plasma testosterone concentration. Minimum and maximum detectable plasma testosterone concentrations were 0.03 ng/ml and 40.00 ng/ml, respectively. Samples with undetectable levels of testosterone were treated as having concentrations at the lower detection limit for statistical analyses. Intra-assay and interassay coefficients of variation were 0.59–41.25% and 10.00%, respectively, (note: samples were run with samples from a previously published experiment [15]).

### Tissue collection and processing

Six to eight hours after lights-on, brains were removed quickly after birds were deeply anesthetized with 4% isoflurane. Within two minutes, brains were bisected at the midline and both were frozen on dry ice for histology. Halved brains were sectioned in the coronal plane at 40 µm on a cryostat, and each section was thaw-mounted serially onto VECTABOND (SP-1800, Vector Laboratories) subbed Superfrost slides. Every third section was Nissl stained and the remaining slides were stored at -80°C until immunolabeling. All histological measurements described below are reported as unilateral numbers or densities.

### Nissl staining

Every third section was Nissl-stained using thionin as follows. Mounted tissue was fixed in 4% paraformaldehyde (in PBS) for 15 minutes, briefly rinsed with distilled water, then soaked in a 1.75 mM solution of thionin acetate in 0.57% sodium acetate and 0.0285% acetic acid in water for up to 10 minutes. Slides were dehydrated using increasing concentrations of ethanol from 70% to 100% ethanol. Slides were dipped in xylenes to remove lipids and mounted with DPX mounting medium (Electron Microscopy Sciences). A detailed Nissl staining protocol is available at https://dx.doi.org/10.17504/protocols.io.261ger8edl47/v1.

### Immunohistochemistry

Tissue preparation for all immunohistochemistry was performed as follows. Slides were slowly defrosted at room temperature and fixed in 4% paraformaldehyde (PFA in phosphate buffered saline (PBS); 10X stock: 80 g NaCl, 2 g KCl, 14.4 g Na2PO4, 2.4 g H2KPO4, 1 L water; diluted to 1X; pH 7.4) for 15 minutes. Slides were rinsed with either PBS or PBS with 0.5% Triton X and 0.5% DMSO (as below).

To visualize BrdU-labeled neurons, sections were fixed, dipped briefly in distilled water, and incubated in freshly made 2N HCl at 37°C for 30 minutes, then rinsed in PDTX. Slides were incubated in 0.03% hydrogen peroxide and avidin/biotin kit solution (Vector Laboratories, according to manufacturer’s instructions), for quenching of endogenous peroxidases and blocking of endogenous avidin and biotin. After blocking in 5% heat-inactivated goat serum (Vector Laboratories, in 5% goat serum in PBS), sections were incubated with mouse anti-BrdU (1:350; G3G4 supernatant, Developmental Studies Hybridoma Bank). Labeling was visualized with DAB staining following incubation with biotinylated goat anti-mouse IgG secondary antibody (1:200; Vector Laboratories, in 5% goat serum in PBS) for 2 hours at room temperature, and amplification with avidin-biotin peroxidase (ABC) complex (Vector Laboratories, Vectastain Elite ABC-HRP Kit) according to the manufacturer’s instructions. To generate a purple to black precipitate for BrdU, a DAB-nickel solution was used (0.05% DAB, 0.05% nickel ammonium sulfate, and 0.015% H2O2 in PBS or TBS, pH 7.0–7.5).

Next tissue was incubated in mouse anti-HuC/D (1:100; antigen 16A11, Invitrogen, A-21271) overnight at 4°C. Labeling was visualized with DAB staining following incubation with biotinylated goat anti-mouse IgG secondary antibody (1:200; Vector Laboratories; in 5% heat-inactivated goat serum) for 2 hours at room temperature, and amplification with avidin-biotin peroxidase (ABC) complex. Neurons were stained with DAB alone (0.05% DAB, 0.015% H2O2 in PBS or TBS, pH 7.0–7.5) to obtain a brown precipitate. A detailed protocol is available at https://dx.doi.org/10.17504/protocols.io.14egn1r8zv5d/v1.

To visualize BrdU-labeled astrocytes, sections were processed as described above, substituting all PDTX rinses with PBS. Sections were sequentially labeled for BrdU (black/purple) using the antibodies described above and for immature or reactive astrocytes (brown) using mouse anti-Vimentin (1:200; Invitrogen, clone V9; 14-9897-82) antibody [17]. Vimentin labeling was visualized with biotinylated goat anti-mouse IgG secondary antibody (1:200; Vector Laboratories), followed by ABC amplification and DAB staining without nickel to produce a brown precipitate. Detailed protocols are available at https://dx.doi.org/10.17504/protocols.io.5qpvoe47bl4o/v1.

To visualize recently proliferative cells and their most recent progeny, tissue was labeled with the Click-iT EdU Cell Proliferation Kit for Imaging (Invitrogen, C10337) with minor modifications (https://dx.doi.org/10.17504/protocols.io.q26g77nb1gwz/v1). The supplied fluorescent azide was replaced with biotin azide (PEG4 carboxamide-6-Azidohexanyl Biotin, Invitrogen, B10184) at a dilution of 1:2000. Otherwise, the Click-iT chemistry reaction was performed according to the manufacturer’s protocol. EdU labeling was amplified using the avidin-biotin peroxidase complex (Vector Laboratories, Vectastain Elite ABC-HRP Kit) according to the manufacturer’s instructions. EdU-biotin azide labeling was visualized using DAB with nickel chromogen as described above to produce a dark purple to black stain. Residual copper from the Click-iT reaction can remain bound in tissue following PBS rinses and may react with DAB to produce a greenish-gray precipitate rather than purple. If background staining was observed, slides were incubated in 1% EDTA (pH 8.0–8.5) for 10 minutes following staining to chelate residual copper. All EdU-positive cells were counted along the ventral portion of the ventricular zone as described below. After completion of chromogenic labeling, slides were dehydrated using increasing concentrations of ethanol: 70% ethanol for 1 minute, 95% ethanol for 30 seconds to several minutes, and 100% ethanol for 30 seconds. Slides were then dipped in xylenes and mounted with DPX mounting medium.

All immunohistochemistry was performed in batches of up to 28 slides with complete tissue sets from randomly chosen birds. Each batch included positive and negative controls. All measurements were made blind to treatment group.

### Morphometric measurements and cytoarchitectural quantification

Volumes of HVC and RA in a randomly chosen hemisphere were determined by tracing the borders of the nuclei identified in Nissl-stained tissue onto paper using a microprojector (Bausch and Lomb). Drawings were scanned and cross-sectional areas were measured using ImageJ (v1.51; NIH; http://rsb.info.nih.gov/ij/). Total volume was calculated from areas of the tracings using the formula for a truncated cone [18].

To determine neuronal and astrocyte densities, all DAB-positive cells that fell within an ocular grid (6.25 x 10^-2^ mm^2^ at 400x) positioned in the center of HVC in each tissue section containing HVC were counted using a Zeiss Axioplan 2 microscope. The number of positive cells were averaged within bird and density calculated using the ocular grid covered volume (i.e., 2.5 x 10^-3^ mm^3^ at 400x). The density of neurons and astrocytes double-labeled for BrdU was quantified using the same procedure. Total numbers of any given cell type within HVC were calculated by multiplying the given cell density for each bird by its unilateral HVC volume. To obtain proliferation levels, all EdU-positive cells in the ventral VZ were counted from the hillock of the ventral VZ medial to HVC out to the most lateral extension of the ventral VZ in all sections that exhibited arching of the VZ, as previously described (Larson et al., 2014).

### Statistical analysis

All raw data are available for physiological, morphometric, and cellular quantification (**SI Table 7**) and song spectral features (**SI Table 8**). Comparisons were made with one-way ANOVAs with experiment group as the factor, and post-hoc Tukey tests for pairwise comparisons between groups. For all counts that did not include BrdU labeling of the two labeling paradigms, all birds in LDT for 28 days were statistically not different and thus pooled (**SI Table 1**). For all counts of BrdU the two paradigms were treated as separate groups (i.e., LDT 2D paradigm 1, LDT 28D paradigm 1, LDT 28D paradigm 2, etc.) in the one-way ANOVA. Song rate was assessed by fitting a quadratic (two-degree) line to the number of songs sung by individual birds on each day of the experiment. Relationships among song features and HVC measures were assessed using pairwise Spearman’s rank-order correlations (Spearman’s ρ). For all statistical tests, p ≤ 0.05 was considered significant. All statistical analyses were performed using JMP Student Edition, version 19 (JMP Statistical Discovery LLC). All figures were produced in R v. 4.5.2 [19] using ggplot2 v. 4.0.3 [20], with data imported using readxl v. 1.4.5 [21], summary statistics (mean ±s.e.m.) calculated using dplyr v. 1.2.1 [22], and axis breaks generated using scales v. 1.4.0 [23] (with the exception of the panel of Spearman’s rank correlation matrices, below) and compiled into figures using Adobe Illustrator (version 2025). Data in figures and SI Tables are presented as mean ±SEM.

### AI usage

We used artificial intelligence tools to help make schematics, specifically the avian brain and cartoon songbirds (Google Gemini), to run exhaustive literature searches (Undermind.ai), and to give editorial feedback on organizational flow of the manuscript (Claude.ai, Anthropic). We also used Claude.ai to generate the plotting code and layout for the Spearman’s rank correlation matrices (**Figure 5**). All rank correlation coefficients and p values were calculated in JMP Student Edition, version 19 and were not produced by AI. AI was used only to display the existing statistical output as figures. The authors checked every AI-assisted image, figure, and data value against the original data and statistical output, and take full responsibility for the accuracy and integrity of the content of this manuscript.

## Results

### Photostimulation and testosterone induce sequential growth of HVC and RA

To confirm that our manipulations induced breeding-like growth of the song production pathway, we measured plasma testosterone and the volumes of HVC and RA. Plasma testosterone was significantly higher in all birds housed for one or more days in long day photoperiods with a testosterone pellet implant (LDT) than in short day photoperiod (SD) controls (ANOVA, F_(76,7)_=11.1941; p<0.0001; **Figure 2B**; **SI Table 2**). After 28 d in LDT, HVC and RA volumes matched those reported for breeding white-crowned sparrows ([2, 10, 24]; F_(84,7)_=7.5791; p<0.0001, F_(64,7)_=3.4873; p=0.0032, respectively; **Figure 2D**; **SI Table 2**). We also quantified the time course of volumetric growth of HVC and RA as birds transitioned into breeding conditions by measuring nuclear volumes across the experimental time course (**Figure 2D**; **SI Table 2**).

**Figure 2.**
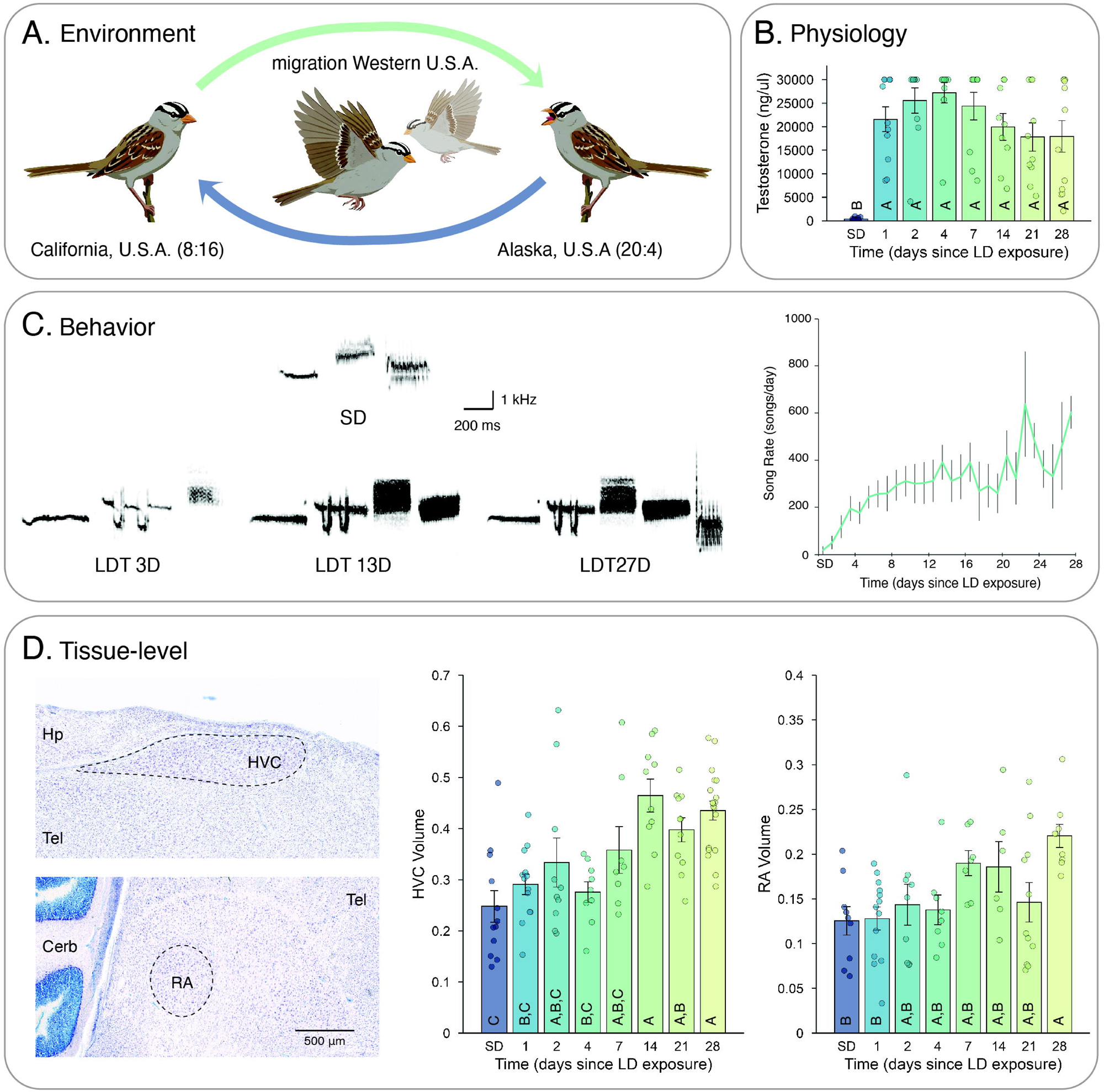
Breeding photoperiod drives coordinated changes in physiology, song, and gross morphology. A) Gambel’s white-crowned sparrows overwinter in California (replicated in the lab as 8L:16D, short days; SD) and migrate through the western United States to breed in Alaska (replicated in the lab as 20L:4D, long days; LD). B) Plasma testosterone (ng/µLl) across the time course of LDT exposure. C) Singing rate (songs/day) of all birds across transition and representative spectrograms of song produced by one individual sparrow as he transitioned from SD to LDT. Under SD, birds sang incomplete songs; by 27 d of LDT, birds produced the complete breeding song, consisting of the introductory whistle, warble, and three buzzes. D) Representative Nissl-stained sections showing HVC (top) and RA (bottom), with HVC and RA volumes (mm^3^) across the time course of LDT exposure. Unilateral HVC volume increased significantly by 14D of LDT, whereas unilateral RA volume increased significantly by 28D of LDT. Abbreviations: Hp, hippocampus; Tel, telencephalon; Cerb, cerebellum. Letters within bars indicate significant differences among groups (one-way ANOVA, Tukey post-hoc pairwise comparisons). All data plotted as mean ±SEM; circles represent individual birds.

HVC volume increased significantly and reached maximal volume by 14D following transition from SD to LDT. HVC volume did not differ significantly between 14D, 21D and 28D time points, indicating that stable breeding growth had been achieved (**Figure 2D**; **SI Table 2**). RA volume increased more slowly, reaching maximal size by 28D of LDT (**Figure 2D**; **SI Table 2**), consistent with the sequential pattern of growth previously described [10]. As anticipated, birds sang increasing numbers of songs with time after transition into breeding conditions (two-degree Polynomial Fit, R^2^=0.1154, p<0.0001; **Figure 2C**; **SI Table 4**). These findings confirm that our experimental manipulations induced breeding-associated growth of the song production pathway and singing behavior.

### HVC neuron and astrocyte number transiently overshoot homeostatic breeding condition levels during regeneration

To determine the time course of neuronal addition to HVC during transition to breeding conditions, we quantified the number of Hu-positive neurons within HVC across the experimental time course. Hu-labeled cell number increased significantly by 14D of LDT compared with SD baseline (F_(7,54)_=9.1230; p<0.0001; post-hoc Tukey, p<0.0001; **Figure 3A**; **SI Table 2**). Hu-positive neuron number exceeded homeostatic breeding condition levels at 14D of LDT, after which neuron number decreased significantly by 28D of LDT (post-hoc Tukey, p<0.0001; **Figure 3A**; **SI Table 2**). Given HVC volume also overshoots the homeostatic breeding size and that neuron number is an inherent product of HVC volume, we also assessed neuron density. We found that Hu-positive neuron density also increased relative to non-breeding conditions (111933 ±6520 cells/mm^3^), peaked at 14D (141950 ±13662 cells/mm^3^) and returned back to homeostatic density by 28D (80630 ±3425 cells/mm^3^; F_(7,58)_=4.4322; p=0.0005; SI Table 2). These data demonstrate that Hu-positive neurons transiently overshoot homeostatic levels during regeneration before returning to baseline as the circuit matures.

**Figure 3.**
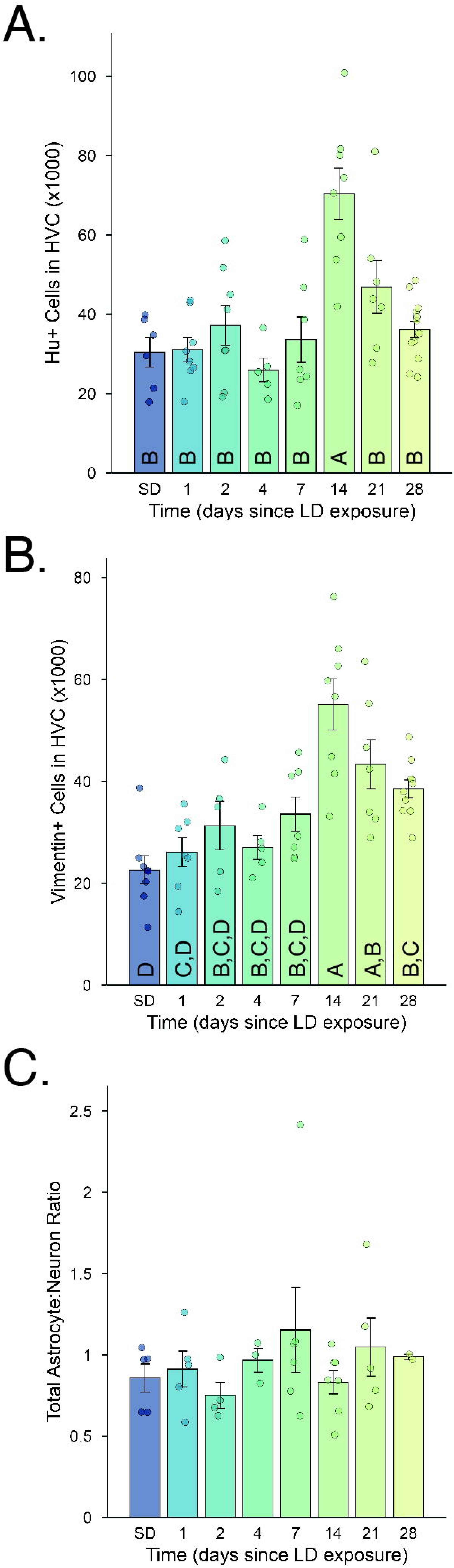
Hu+ and Vimentin+ cell numbers overshoot and then correct during rapid HVC growth. A) Number of Hu+ neurons in one hemisphere of HVC across the time course of LDT exposure. HVC neuron number peaked at 14D following transition to breeding conditions. B) Number of Vimentin+ astrocytes in HVC across the time course of LDT exposure. Vimentin+ cell number also peaked at 14D. C) Ratio of total Vimentin+ astrocytes to Hu+ neurons in HVC across the time course of LDT exposure. Letters within bars indicate significant differences among groups (one-way ANOVA, Tukey post-hoc pairwise comparisons). All data plotted as mean ±SEM; circles represent individual birds.

Likewise, we quantified the number of Vimentin-positive astrocytes within HVC across the experimental time course and found that HVC astrocyte number increased significantly by 14D of LDT (ANOVA, F_(7,49)_=9.4259; p<0.0001; **Figure 3B**; **SI Table 2**), paralleling the pattern of neuronal addition (**SI Table 6**). After reaching peak at 14D, Vimentin-positive astrocyte number returned to homeostatic breeding condition levels between 21D and 28D LDT (post-hoc Tukey, 14D to SD p<0.0001; 14D to 28D p=0.0130). Given the similar timing of pool expansion, we calculated the ratio of Vimentin-positive astrocytes to Hu-positive neurons within each bird and found that the ratio remained stable across all time points (ANOVA, F_(7,34)_=0.8484; p=0.5559; **Figure 3C**; **SI Table 2**). Together, these data indicate that both the neuronal and glial populations are dynamically regulated during circuit regeneration and that both populations transiently overshoot in number before normalizing to elevated, breeding condition homeostatic numbers.

### HVC regeneration is driven by survival of neuroblasts born prior to breeding conditions

To determine the origin timing of newly added neurons in HVC during regeneration, we quantified the number of BrdU-positive neurons in HVC from two birth-dated cohorts: cells born 2 to 30 days prior to the initiation of breeding conditions (Paradigm 1) and cells born during the period of active HVC growth (Paradigm 2; **Figure 1C**). The number of 28-day old BrdU-positive neurons labeled prior to transition for varying periods into breeding conditions increased significantly in birds housed in LDT for 14 to 21D (ANOVA, F_(8,51)_=5.7337; p<0.0001; **Figure 4A&D**; **SI Table 3**), indicating that neurons born 14 to 7 days prior to the onset of breeding conditions were preferentially incorporated and retained within HVC during regeneration. By contrast, the number of BrdU-positive neurons born during the first one to five days of active HVC growth, was low compared to those labeled 14 and 7 days prior to transition into breeding condition (post-hoc Tukey, p=0.0002 and p=0.0134, respectively) and did not differ significantly from numbers of birds that remained in SD or LDT for 28D (post-hoc Tukey, both p=1.000; **Figure 4A&D**; **SI Table 3**). Together these findings indicate that new neuron addition to HVC during regeneration is driven predominantly by the survival and incorporation of neuroblasts born prior to the onset of breeding conditions, rather than by the birth and immediate incorporation of neurons generated during active circuit growth.

**Figure 4.**
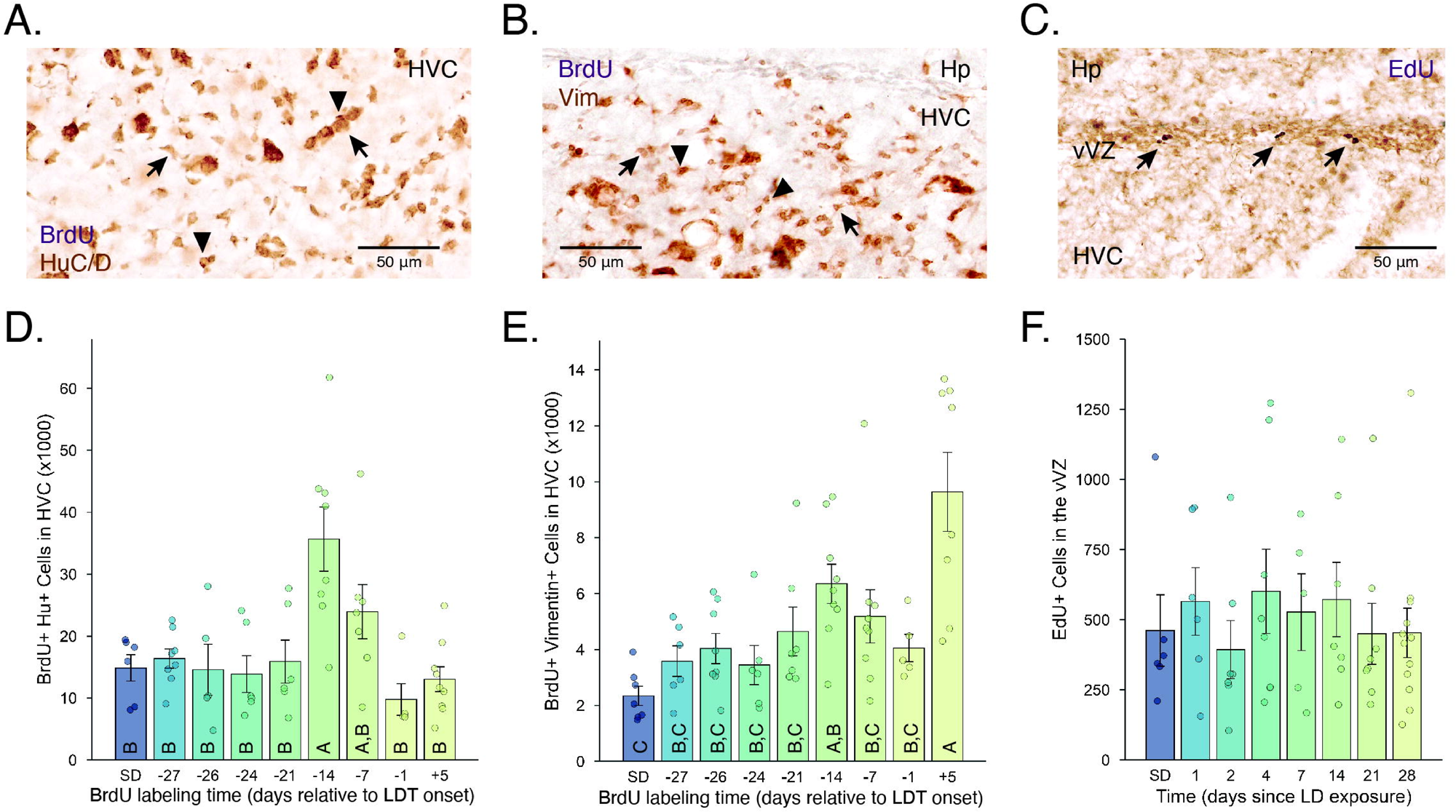
Neurogenesis and gliogenesis in HVC depend on the timing of cell birth relative to the transition to breeding conditions. A–C) Representative images of (A) BrdU/Hu double labeling in HVC; (B) BrdU/Vimentin double labeling in HVC; (C) EdU+ cells in the vVZ. BrdU and EdU labeling in the nucleus is stained dark purple, whereas Hu and Vimentin labeling in the cytoplasm is stained brown. Arrow heads indicate BrdU and Hu or Vimentin double-labeled cells; arrows indicate Hu, Vimentin or EdU single-labeled cells. D) Number of BrdU+/Hu+ neurons in one hemisphere of HVC of birds labeled with BrdU at different times relative to transition to LDT with all tissue collected after 28 days following the final BrdU pulse. Survival of new neurons was highest in cells born 14D before transition into LDT. E) Number of BrdU+/Vimentin+ cells in HVC of one hemisphere by BrdU labeling time. New Vimentin+ cells were most numerous in cells born 5 d after transition into LDT. F) Number of EdU+ cells in the vVZ of one hemisphere across the time course of LDT exposure. Proliferation in the vVZ did not differ significantly across time points. Letters within bars indicate significant differences among groups (one-way ANOVA, Tukey post-hoc pairwise comparisons). All data plotted as mean ± SEM; circles represent individual birds.

**Figure 5.**
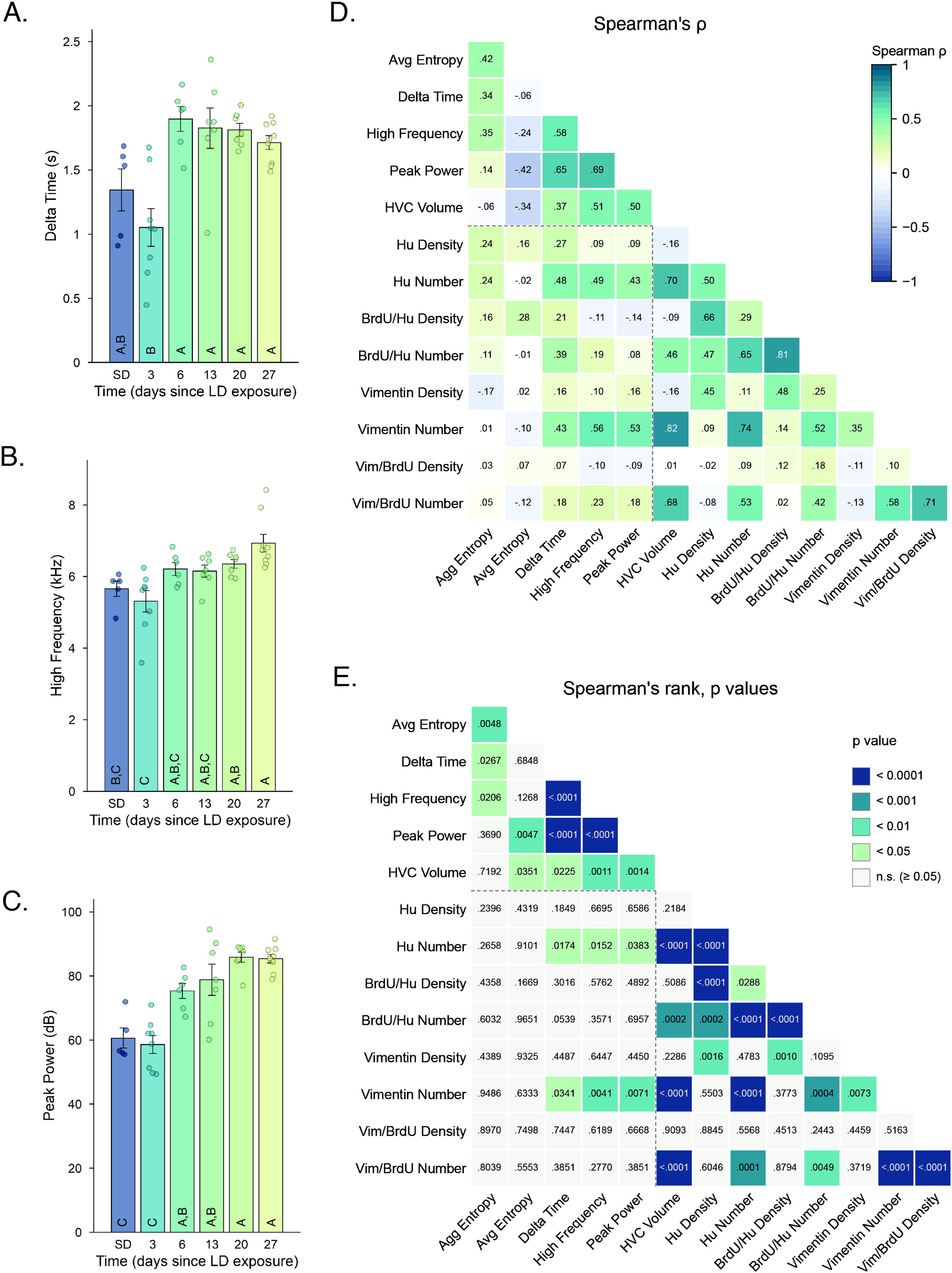
Song features covary with each other and with HVC volume and cell number during regeneration. A–C) Song features across the time course of LDT exposure: (A) delta time (s); (B) high frequency (kHz); (C) peak power (dB). Letters within bars indicate significant differences among groups (one-way ANOVA, Tukey post-hoc comparisons). All data plotted as mean ±SEM; circles represent individual birds. Example of representative songs across the experimental time course from one bird available in **Figure 2**. D) Correlation coefficients (Spearman’s ρ) for each pair of variables. Cell color shows the strength and direction of the correlation, from navy (negative) through white (ρ = 0) to teal (positive), and each cell is labelled with its ρ value. E) The p value for each correlation in D. Cell color shows the significance range (< 0.0001, < 0.001, < 0.01, < 0.05, or not significant [n.s., p ≥ 0.05]), and each cell is labelled with its exact p value. The dashed line separates the song measures from the tissue-level measures.

### New astrocytes in HVC are born during rather than prior to the onset of breeding conditions

To assess the origin timing of astrocytes surviving 28 days within HVC, we quantified Vimentin-positive cells within HVC that co-labeled with BrdU. We found that the addition of new BrdU-positive, Vimentin-positive cells was consistently low when the incoming cohort of new astrocytes were labeled preceding exposure to breeding conditions (i.e., Paradigm 1 labeling; ANOVA, F_(8,56)_=6.6152; p<0.0001; **Figure 4B&E**; **SI Table 3**), including the 14D time point that corresponds to the time of maximal new-neuron survival (-14D to SD, post-hoc Tukey, p=0.0608). In contrast to this result and that of neurons, we found the number of BrdU-positive Vimentin-positive cells was significantly elevated during the first week of LDT exposure compared with earlier BrdU-labeled time points (5D to SD, post-hoc Tukey, p<0.0001; **Figure 4B&E**; **SI Table 3**). Further comparing the ratio of new Vimentin-positive astrocytes to new Hu-positive neurons, we found a significant effect of the timing of BrdU labeling (F_(8,35)_=12.0531; p<0.0001), with labeling after onset of breeding conditions significantly elevated relative to all timepoints of labeling prior to breeding condition onset (**SI Table 3**). These data indicate that the majority of newly added astrocytes are born and incorporated into HVC early, but not before HVC regeneration begins. The difference in timing of new astrocyte addition from that of new neurons suggests that distinct regulatory mechanisms govern the fate specification and timing of addition of neurons versus astrocytes during circuit regeneration.

### Neural progenitor cell proliferation in the vVZ remains constant during HVC regeneration

Two alternative hypotheses make opposite predictions about how NPCs respond during regeneration. If regeneration relies on new production, as injury models assume, NPC proliferation should increase as HVC grows, producing a proliferative burst coincident with circuit regrowth. The reciprocity assumption predicts that proliferation should decrease during regeneration, as cell death subsides and survival of adult-born neurons increases (Larson et al., 2014). To test these alternative models, we quantified NPC proliferation in the ventral ventricular zone (vVZ; cells labeled by an EdU pulse 2 h before tissue harvest) across the regeneration time course and found that proliferation did not change at any time point relative to SD controls (ANOVA, F_(7,51)_=0.3789; p=0.9105; **Figure 4C&F**; **SI Table 2**). The number of EdU-positive cells in the vVZ did not rise during active HVC growth (7 to 14D) or fall as growth stabilized (21 to 28D). Interestingly, proliferation did not decrease during the 14 to 28D interval, when neuron number was decreasing from its peak, suggesting that unlike the death that accompanies degeneration, neuronal loss during growth produced no detectable proliferative response. All together these data support neither hypothesis and indicate that HVC regeneration is driven by the survival and integration of neuroblasts that already existed when breeding conditions began, rather than by new production during regrowth.

### Song recovers progressively and is maintained despite cell culling

As the song production pathway regenerated, multiple spectral and temporal features of song progressively reached breeding-like values (**Figure 5A – C**; **SI Table 5**). Song duration (delta time) increased significantly by 6D of LDT, after which duration remained steady (ANOVA, F_(5,37)_=10.5145; p<0.0001). Song power measures (energy, peak power and maximum power) rose as early as 3D of LDT but reached their full increase only by 20D (F_(5,37)_=17.4881, 17.0047 and 17.0447, respectively; all p<0.0001). High frequency reached significance by 20D (F_(5,37)_=7.1921; p<0.0001), likely reflecting the return of the full spectrum of the high-frequency buzz syllables characteristic of breeding song. These changes follow the same time course as HVC growth: duration increased as neuron and Vimentin-positive cell numbers first rose (**Figure 2**), and power reached its maximum as both populations peaked.

Several song features changed with a similar pattern across the regeneration phase (**Figure 5D&E**; **SI Table 6**). Delta time correlated with peak power (ρ=0.6536, p<0.0001) and with high frequency (ρ=0.5760, p<0.0001), and high frequency correlated with peak power (ρ=0.6895, p<0.0001). Aggregate entropy correlated more weakly with high frequency (ρ=0.3520, p=0.0206) and delta time (ρ=0.3378, p=0.0267). These features therefore rose as a coordinated set, consistent with birds moving from non-breeding to full breeding song.

Interestingly, none of these song measures declined after reaching breeding values, even as HVC neuron and Vimentin-positive cell numbers fell from their 14D peak to stable breeding levels (**Figures 3A&B and 5A – C**). The lack of subsequent change in song indicates that song quality is maintained through the culling phase and that once full breeding song is established, song spectral features of breeding condition do not depend on the excess neurons and Vimentin-positive cells added during regeneration overshoot.

### Full song production is associated with HVC size and cell number

To further test the relationship between HVC cytoarchitecture and plasticity and song spectral features, we performed pairwise Spearman’s rank analyses (**Figure 5D&E**; **SI Table 6**). We found, as expected, that new cells were added to HVC in parallel with the expansion of the resident populations. New neuron density increased with total neuron density (ρ=0.6583, p<0.0001), and new Vimentin-positive astrocytes increased with total Vimentin-positive astrocytes (ρ=0.5763, p<0.0001). Neuronal and glial pools also grew together: Vimentin-positive astrocyte density increased with neuron density (ρ=0.4519, p=0.0016), and new Vimentin-positive astrocytes increased with both total neuron number (ρ=0.5270, p=0.0001) and new neuron number (ρ=0.4168, p=0.0049; **Figure 5D&E**; **SI Table 6**).

Finally, we assessed whether HVC regeneration is associated with the song features that define full breeding song. HVC volume correlated positively with high frequency (ρ=0.5096, p=0.0011), peak power (ρ=0.4995, p=0.0014) and delta time (ρ=0.3693, p=0.0225; **Figure 5D&E**; **SI Table 6**). Vimentin-positive astrocyte number also correlated with high frequency (ρ=0.5643, p=0.0041), peak power (ρ=0.5348, p=0.0071) and delta time (ρ=0.4339, p=0.0341; **Figure 5D&E**; **SI Table 6**). Neuron number correlated with high frequency (ρ=0.4869, p=0.0152), delta time (ρ=0.4809, p=0.0174) and peak power (ρ=0.4252, p=0.0383; **Figure 5D&E**; **SI Table 6**). All together, based on timing of all the above events and the results of the Spearman’s rank analyses, our data suggest that: 1) HVC cytoarchitecture changed in a coordinated fashion during regeneration, and 2) new neuron and Vimentin+ cell addition coincided with expansion of the resident populations and with the emergence of full breeding song.

## Discussion

Whether regeneration of an adult circuit simply reverses prior degeneration has remained unresolved. Here, at the highest temporal resolution to date, we characterized cellular dynamics during natural, seasonal regeneration of HVC, confirming the sequential volumetric growth and neuronal addition previously established in this species [10, 25], while revealing new complexity in the underlying cellular mechanisms. Whereas degeneration is characterized by cell death and reactive proliferation, regeneration occurred without a change in proliferation and was driven instead by selective survival of a preexisting cohort of new neurons and a breeding-associated shift in fate toward the astrocytic lineage. Breeding song recovered progressively and was maintained even as excess neurons and astrocytes were culled.

### Regeneration draws on a preexisting reserve of neuroblasts rather than new production

Seasonal regeneration of HVC has long been attributed to recruitment of adult-born neurons [10, 26, 27], but whether this reflects increased production or increased survival of new neurons had not been resolved. We found that neurons added to HVC during regeneration were born predominantly before breeding conditions began, whereas neurons born during active growth were rarely added within 28 days. This timing is consistent with the time required for new neurons to migrate and mature [28], which limits their contribution to the first week of growth.

Instead, rising photoperiod and testosterone likely creates a permissive niche that determines which neuroblasts survive and integrate [28], likely through testosterone-mediated up-regulation of the VEGF-angiogenesis-BDNF cascade and mTOR-dependent signaling [29-31].

### Proliferation is asymmetrically regulated across the degeneration-regeneration cycle

If degeneration and regeneration were reciprocal, the death-driven proliferation of degeneration would predict the converse during growth, specifically that increased survival of adult-born neurons would decrease NPC proliferation. Our data support neither this prediction nor the increased production predicted by the neurogenic view. Neuron number overshot breeding levels at 14 days, requiring loss of neurons added in the first two weeks. Whereas neuronal death during degeneration is followed by very rapid reactive VZ proliferation [2], the presumed death accompanying this correction produced no detectable change in proliferation. Two explanations remain: either the signals regulating NPC proliferation do not change during regeneration, or reciprocal and neurogenic influences offset one another. Distinguishing these will require manipulating cell death and hormonal signaling independently during regeneration.

### Astrocytes are added to regenerating HVC in timing and mechanisms that differ from neurons

Astrocyte number paralleled neuron number, overshooting at 14 days and returning to breeding levels by 28 days. This parallel suggests that the two populations are coordinated, potentially through secreted factors or signals tied to the space and metabolic demand of new neurons, consistent with regulation of astrocyte addition by local tissue signals in other systems [32]. The two populations differed, however, in birth timing. New neurons were born before breeding conditions began, whereas new astrocytes were born primarily during the first week of growth. Because vVZ proliferation did not change, this shift cannot reflect greater progenitor output. Two non-exclusive explanations are possible. First, cells entering HVC may shift from neuronal toward astrocytic fate at the onset of breeding conditions, consistent with our finding that cells labeled during the first week rarely became neurons but contributed substantially to new astrocytes. Candidate regulators include steroid receptor expression in differentiating neurons and glia [33], neurotrophin availability via the testosterone-VEGF-BDNF cascade [30, 34], and extracellular matrix remodeling through perineuronal nets and matrix metalloproteinases [35, 36]. Such a shift could also cap HVC growth. If cells born during regeneration become astrocytes, peak neuron number is bounded by the neuroblast reserve generated before breeding, and culling between 14 and 28 days corrects the overshoot. Under this model, fate specification determines where it settles. Second, new astrocytes may arise by local division within HVC or from a progenitor pool outside the region we sampled [37]. In adult female canaries, testosterone stimulated glial and endothelial proliferation in and around HVC, whereas neurogenesis was hormone-independent [30]. If breeding conditions likewise drive local gliogenesis in white-crowned sparrows, glial and neuronal addition would be regulated separately by origin as well as timing. Lineage tracing from the VZ and the HVC parenchyma during the first week of breeding conditions will be needed to distinguish these possibilities.

### Regeneration overshoots and corrects to homeostatic breeding condition levels

The overshoot and correction in neuron number resemble the overproduction and pruning of developing circuits [38, 39], suggesting that the regenerating adult brain may recapitulate developmental processes. Our behavioral data argue against one function of the overshoot: sustaining breeding song. Song duration, power, and frequency reached breeding values during cell addition and did not decline as neuron and astrocyte numbers fell from their 14 day peak.

Transiently elevated cell numbers may instead speed song recovery, or may represent a necessary intermediate state that is pruned to achieve stable circuit function; our data cannot distinguish these. Testing whether new neuron addition is causally required for behavioral recovery is a critical next step, particularly given evidence that adult neurogenesis contributes to song function [40-42].

### Linking cellular dynamics to song recovery

Song features recovered at different times, with duration, power, and frequency changing together. Song stereotypy is known to increase as the song nuclei grow [10, 12], and our data extend this relationship to specific cellular events. Full song production was associated with HVC volume, neuron number, and astrocyte number, but not with neuron or astrocyte density. Song therefore tracked how much HVC had grown and how many cells it contained rather than how densely they were packed. These correlations partly reflect a shared time course and do not establish causation, but they identify the strongest candidates for experimental manipulation. Depleting progenitors adjacent to HVC increases the variability of testosterone-induced song in canaries [41], suggesting that the survival-driven neuronal addition we describe has behavioral consequences.

Because song tracked cell number, the processes that determine neuronal recruitment likely shape behavioral recovery. Astrocytes are candidates for coordinating these processes.

New astrocytes were born at the onset of regeneration, ahead of the peak in neuron number, and astrocyte number was associated with full song nearly as strongly as neuron number and HVC volume. These observations suggest a unifying model in which early astrocyte addition supports the recruitment and survival of new neurons, and through them the recovery of breeding song.

Glia could support neuronal addition in at least three ways. Structurally, new neurons migrate from the VZ into HVC along Vimentin-positive radial glial fibers [43], so adding or extending these fibers early in regeneration could increase the number of preexisting neuroblasts reaching HVC (but see [44]). Astrocytes also provide mature neurons structural support, wrapping their somata and synapses and promoting synapse formation and stability [45], so new astrocytes could also help incoming neurons form and keep their connections. Trophically, new HVC neuron survival depends on BDNF [29]. Endothelial cells provide BDNF through testosterone-induced angiogenesis [30], and astrocytes, which regulate neurotrophin availability and integration of new neurons in other systems [46, 47], could provide another source. Endocrinologically, songbird VZ progenitors appear largely insensitive to sex steroids [48, 49], but astrocytes can express aromatase and produce estrogen locally [50], so new glia could relay systemic hormonal signals to neighboring neurons. Our data cannot establish whether astrocytes drive neuronal recruitment or respond to it, and because both new and mature neurons depend on astrocytes for survival, manipulating astrocytes is unlikely to separate these possibilities cleanly.

### Conclusion: Divergence across levels of biological organization

Together, our findings support the hypothesis that degeneration and regeneration diverge increasingly at lower levels of biological organization. At the organismal level, both phases are triggered by the same cues, photoperiod and testosterone, acting in opposite directions. At the tissue level, HVC and RA follow broadly opposing volumetric trajectories with differing time courses. At the cellular level, the phases diverge sharply: degeneration is dominated by cell death and reactive proliferation, whereas regeneration is dominated by selective survival of preexisting neuroblasts under constant proliferation, an early shift toward astrocytic fate, and overshoot followed by correction. Stage-specific gene expression in HVC and RA [13, 16] suggests that this divergence extends to the molecular level. Behaviorally, song recovered progressively and was maintained through the correction in cell number.

This asymmetry has broad implications for brain resilience not only to natural environmental fluctuations, but also to injury, disease and aging. If circuit restoration depends primarily on survival signals rather than proliferative capacity, then recovery after circuit loss is limited less by progenitor availability than by the reserve of preexisting neuroblasts and the hormonal and microenvironmental conditions that determine their fate. With its naturally occurring, reversible, and behaviorally consequential cycle of degeneration and regeneration, the songbird HVC is well positioned to identify principles of adult circuit maintenance that are likely conserved across vertebrates and therapeutically beneficial.

## Acknowledgements

We thank K. Lent, E. Brenowitz, D. Perkel, and Larson lab members for assistance with bird collections and care. We thank Yuchen Sun, Brian Setijono, and Yekaterina Tokareva for contributions to tissue processing and behavioral recording. This work was supported by NSF NRT-ROL 2021791 (to M.R.Y.), NSF NRT-ROL 2021791 (to W.C.T.),

Harrison Research Award, UVA (to E.A.S), NIH R35 GM150562 (to T.A.L).

