## Supplemental Table for "Temporally Dissociated Neuronal Addition and Astrocyte Population Expansion Drive Regeneration of an Adult Sensorimotor Circuit": SI Table 1.pdf

SI Table 1. Comparison between stable breeding groups (28D LDT)

| | **5D BrdU** | **-1D BrdU** | **Student T-test** |
|---|---|---|---|
| **HVC V** | 0.47 ± 0.03 | 0.40 ± 0.02 | p=0.0657 |
| **HuC/D Number** | 34433 ± 2342 | 45036 ± 3484 | p=0.2460 |
| **Vimentin Number** | 37706 ± 1124 | 37823 ± 4592 | p=0.6821 |
| **EdU vVZ** | 457 ± 151 | 448 ± 55 | p=0.9599 |

Data presented as mean ± standard error
