## Supplemental Table for "Temporally Dissociated Neuronal Addition and Astrocyte Population Expansion Drive Regeneration of an Adult Sensorimotor Circuit": SI Table 2.pdf

SI Table 2. Physiological, morphological, and cytoarchitectural dynamics during HVC regeneration

| | SD | 1D | 2D | 4D | 7D | 14D | 21D | 28D | ANOVA (F;p) |
|---|---|---|---|---|---|---|---|---|---|
| **Number (n=)** | 12 | 13 | 11 | 10 | 10 | 10 | 11 | 22 | |
| **Minimum Age (months** | 33 ± 3 | 33 ± 8 | 28 ± 2 | 26 ± 2 | 34 ± 4 | 28 ± 4 | 28 ± 1 | 33 ± 2 | $F_{(7,38)}=0.5838$; $p=0.7647$ |
| **Testosterone (ng/µl)** | 383 ± 77[b] | 21567 ± 2623[a] | 25559 ± 2681[a] | 27207 ± 2166[a] | 24369 ± 2904[a] | 19958 ± 2865[a] | 17816 ± 3026[a] | 17935 ± 3357[a] | **$F_{(7,76)}=11.1941$; $p<0.0001$** |
| **Morphometrics** | | | | | | | | | |
| HVC V | 0.25 ± 0.03[c] | 0.29 ± 0.02[b,c] | 0.33 ± 0.05[a,b,c] | 0.28 ± 0.02[b,c] | 0.36 ± [a,b,c] | 0.46 ± 0.03[a] | 0.40 ± 0.02[a,b] | 0.44 ± 0.02[a] | **$F_{(7,84)}=7.5791$; $p<0.0001$** |
| RA V | 0.13 ± 0.02[b] | 0.13 ± 0.01[b] | 0.14 ± 0.02[a,b] | 0.14 ± 0.02[a,b] | 0.19 ± 0.01[a,b] | 0.19 ± 0.03[a,b] | 0.15 ± 0.02[a,b] | 0.22 ± 0.01[a] | **$F_{(7,64)}=3.4873$; $p=0.0032$** |
| Telencephalon V | 255 ± 22 | 302 ± 35 | 333 ± 36 | 261 ± 21 | 237 ± 10 | 278 ± 27 | 309 ± 33 | 282 ± 34 | $F_{(7,62)}=1.1363$; $p=0.3525$ |
| HVC/Tel | 0.0010 ± 0.0001[b] | 0.0010 ± 0.0002[b] | 0.0011 ± 0.0002[a,b] | 0.0011 ± 0.0001[a,b] | 0.0015 ± 0.0002[a,b] | 0.0018 ± 0.0002[a] | 0.0014 ± 0.0001[a,b] | 0.0017 ± 0.0002[a,b] | **$F_{(7,59)}=3.7718$; $p=0.0019$** |
| **HVC Cytoarchitecture** | | | | | | | | | |
| HuC/D Density (per $mm^3$) | 111933 ± 6520[a,b] | 116100 ± 8163[a,b] | 104486 ± 12906[a,b] | 98267 ± 8224[a,b] | 87832 ± 9866[b] | 141950 ± 13662[a] | 121943 ± 15386[a,b] | 80630 ± 3425[b] | **$F_{(7,58)}=4.4322$; $p=0.0005$** |
| HuC/D Number | 30357 ± 3720[b] | 31061 ± 3065[b] | 37187 ± 5064[b] | 25974 ± 3005[b] | 33600 ± 5681[b] | 70355 ± 6498[a] | 46887 ± 6649[b] | 36100 ± 2083[b] | **$F_{(7,54)}=9.1230$; $p<0.0001$** |
| Vimentin Density (per $mm^3$) | 95050 ± 4931[a,b] | 104629 ± 6079[a,b] | 104167 ± 14592[a,b] | 101200 ± 5921[a,b] | 96400 ± 6921[a,b] | 118175 ± 8445[a] | 116057 ± 7955[a] | 81221 ± 5186[b] | **$F_{(7,53)}=3.1720$; $p=0.0071$** |
| Vimentin Number | 22624 ± 2753[d] | 26077 ± 2802[c,d] | 31314 ± 4773[b,c,d] | 27025 ± 2346[b,c,d] | 33567 ± 3381[b,c,d] | 55099 ± 5034[a] | 43356 ± 4805[a,b] | 38490 ± 1758[b,c] | **$F_{(7,49)}=9.4259$; $p<0.0001$** |
| Astrocyte to Neuron Ratio | | | | | | | | | |
| Number | 0.86 ± 0.09 | 0.91 ± 0.11 | 0.75 ± 0.08 | 0.97 ± 0.07 | 1.15 ± 0.26 | 0.83 ± 0.07 | 1.04 ± 0.18 | 0.99 ± 0.04 | $F_{(7,34)}=0.8484$; $p=0.5559$ |
| **vVZ EdU Number** | 461 ± 127 | 565 ± 120 | 393 ± 104 | 601 ± 150 | 527 ± 137 | 572 ± 133 | 450 ± 109 | 453 ± 88 | $F_{(7,51)}=0.3789$; $p=0.9105$ |

Data presented as mean ± standard error. Letters denote statistically significant groups with post-hoc Tukey.
