## Supplemental Table for "Temporally Dissociated Neuronal Addition and Astrocyte Population Expansion Drive Regeneration of an Adult Sensorimotor Circuit": SI Table 3.pdf

SI Table 3. Cellular level plasticity during HVC regeneration

| | SD<br>(28D SD) | -27D<br>(1D LDT) | -26D<br>(2D LDT) | -24D<br>(4D LDT) | -21D<br>(7D LDT) | -14D<br>(14D LDT) | -7D<br>(21D LDT) | -1D<br>(28D LDT) | 5D LDT<br>(28D LDT) | ANOVA | Post-hoc Tukey -14D to SD | Post-hoc Tukey -1D to SD | Post-hoc Tukey -1D to 5D LDT | Post-hoc Tukey SD to 5D LDT |
|---|---|---|---|---|---|---|---|---|---|---|---|---|---|---|
| **BrdU co-labeled HuC/D** | | | | | | | | | | | | | | |
| Density (per $mm^3$) | 53466 ± 4904[a,b,c] | 61900 ± 5308[a,b] | 39440 ± 6011[a,b,c] | 48933 ± 6098[a,b,c] | 44533 ± 7969[a,b,c] | 72100± 10075[a] | 61314 ± 9948[a,b] | 23800 ± 4558[b,c] | 27066 ± 3465[c] | $\mathbf{F_{(8,52)}=5.7961}$; $\mathbf{p=0.0001}$ | 0.8696 | 0.9922 | 1.0000 | 0.4435 |
| Number | 14868 ± 2125[b] | 16382 ± 1549[b] | 14563 ± 4131[b] | 13878 ± 2983[b] | 15899 ± 3462[b] | 35661 ± 5176[a] | 23940 ± 4384[a,b] | 9769 ± 2562[b] | 13050 ± 2003[b] | $\mathbf{F_{(8,51)}=5.7337}$; $\mathbf{p<0.0001}$ | **0.0055** | 0.9993 | 1.0000 | 1.0000 |
| **BrdU co-labeled Vimentin** | | | | | | | | | | | | | | |
| Density (per $mm^3$) | 10000 ± 837[b] | 14200 ± 2248[a,b] | 12711 ± 2017[a,b] | 12067 ± 1686[a,b] | 13143 ± 1773[a,b] | 13556 ± 1581[a,b] | 13316 ± 2160[a,b] | 9333 ± 572[b] | 20000 ± 2174[a] | $\mathbf{F_{(8,59)}=2.8027}$; $\mathbf{p=0.0106}$ | 0.9904 | 1.0000 | **0.0225** | **0.0179** |
| Number | 2348 ± 341[c] | 3583 ± 547[b,c] | 4037 ± 539[b,c] | 3446 ± 705[b,c] | 4647 ± 871[b,c] | 6349 ± 704[a,b] | 5189 ± 948[b,c] | 4055 ± 490[b,c] | 9639 ± 1412[a] | $\mathbf{F_{(8,56)}=6.6152}$; $\mathbf{p<0.0001}$ | 0.0608 | 0.9954 | **0.0066** | $\mathbf{<0.0001}$ |
| **New astrocytes to new neurons** | | | | | | | | | | | | | | |
| Number | 0.18 ± 0.01[b] | 0.22 ± 0.05[b] | 0.29 ± 0.05[b] | 0.24 ± 0.03[b] | 0.33 ± 0.08[b] | 0.22 ± 0.04[b] | 0.24 ± 0.05[b] | 0.17[b] | 0.73 ± 0.06[a] | $\mathbf{F_{(8,35)}=12.0531}$; $\mathbf{p<0.0001}$ | 0.9999 | 1.0000 | 0.0067 | $<0.0001$ |

Duration of days calculated from the last day of BrdU pulses. Data presented as mean ± standard error. Letters denote statistically significant groups with post-hoc Tukey.
