## Supplemental Table for "Temporally Dissociated Neuronal Addition and Astrocyte Population Expansion Drive Regeneration of an Adult Sensorimotor Circuit": SI Table 4.pdf

SI Table 4. Number of songs per day across rapid regeneration

| Day of experiment | N (birds) | Mean songs per day | SD | SEM |
| --- | --- | --- | --- | --- |
| 0 | 2 | 18 | 29 | 17 |
| 1 | 5 | 51 | 63 | 28 |
| 2 | 10 | 119 | 153 | 48 |
| 3 | 14 | 196 | 199 | 53 |
| 4 | 13 | 178 | 167 | 46 |
| 5 | 10 | 245 | 154 | 49 |
| 6 | 12 | 259 | 199 | 58 |
| 7 | 12 | 260 | 260 | 75 |
| 8 | 11 | 296 | 218 | 66 |
| 9 | 11 | 313 | 215 | 65 |
| 10 | 11 | 302 | 276 | 83 |
| 11 | 10 | 305 | 282 | 89 |
| 12 | 12 | 315 | 312 | 90 |
| 13 | 13 | 394 | 267 | 74 |
| 14 | 13 | 314 | 324 | 90 |
| 15 | 7 | 332 | 253 | 96 |
| 16 | 7 | 394 | 221 | 84 |
| 17 | 7 | 270 | 335 | 127 |
| 18 | 6 | 294 | 226 | 92 |
| 19 | 8 | 261 | 239 | 85 |
| 20 | 7 | 422 | 283 | 107 |
| 21 | 8 | 325 | 315 | 111 |
| 22 | 3 | 643 | 390 | 225 |
| 23 | 3 | 487 | 131 | 75 |
| 24 | 3 | 365 | 138 | 80 |
| 25 | 3 | 334 | 237 | 137 |
| 26 | 3 | 464 | 324 | 187 |
| 27 | 3 | 608 | 120 | 69 |
