## Supplemental Table for "Temporally Dissociated Neuronal Addition and Astrocyte Population Expansion Drive Regeneration of an Adult Sensorimotor Circuit": SI Table 5.pdf

SI Table 5. Quantification of song spectral features during HVC regeneration

| | SD | 1D | 3D | 6D | 13D | 20D | 27D | ANOVA |
|---|---|---|---|---|---|---|---|---|
| **Agg Entropy (bits)** | 4.105 ± 0.346 | 4.336 | 4.144 ± 0.257 | 4.230 ± 0.278 | 4.137 ± 0.213 | 4.212 ± 0.199 | 4.255 ± 0.165 | $F_{(37,6)}=0.0606$; $p=0.9990$ |
| **Avg Entropy (bits)** | 3.430 ± 0.168 [a] | 3.79 [a] | 3.199 ± 0.232 [a] | 3.087 ± 0.088 [a] | 2.893 ± 0.064 [a] | 2.827 ± 0.081 [a] | 2.794 ± 0.065 [a] | **$F_{(37,6)}=2.935$; $p=0.0195$** |
| **Avg Power (dB)** | 36.877 ± 2.206 [b,c] | 39.606 [a,b,c] | 35.873 ± 2.485 [c] | 48.925 ± 2.176 [a,b] | 53.114 ± 4.613 [a] | 60.431 ± 1.608 [a] | 59.570 ± 1.525 [a] | **$F_{(37,6)}=14.6626$; $p<0.0001$** |
| **Delta Freq (Hz)** | 3377.963 ± 266.005 [a,b] | 2328.861 [a,b] | 2590.992 ± 300.942 [b] | 4166.417 ± 263.206 [a] | 3785.702 ± 338.160 [a,b] | 3803.095 ± 131.402 [a,b] | 4436.374 ± 347.825 [a] | **$F_{(37,6)}=5.0007$; $p=0.0008$** |
| **Delta Time (s)** | 1.345 ± 0.164 [a,b] | 0.392 [b] | 0.975 ± 0.151 [b] | 1.897 ± 0.097 [a] | 1.827 ± 0.157 [a] | 1.813 ± 0.050 [a] | 1.713 ± 0.053 [a] | **$F_{(37,6)}=10.5145$; $p<0.0001$** |
| **Energy (dB)** | 72.526 ± 3.018 [c] | 68.172 [b,c] | 68.510 ± 2.772 [c] | 87.566 ± 2.191 [a,b] | 91.100 ± 5.261 [a,b] | 98.656 ± 1.561 [a] | 98.133 ± 1.628 [a] | **$F_{(37,6)}=17.4881$; $p<0.0001$** |
| **High Freq (Hz)** | 5657.505 ± 216.430 [b,c] | 4717.611 [b,c] | 5299.484 ± 266.354 [c] | 6213.683 ± 181.818 [a,b,c] | 6154.190 ± 169.250 [a,b,c] | 6354.417 ± 119.063 [a,b] | 6932.869 ± 247.471 [a] | **$F_{(37,6)}=7.1921$; $p<0.0001$** |
| **Low Freq (Hz)** | 2279.546 ± 110.550 | 2388.75 | 2708.490 ± 163.147 | 2047.266 ± 104.055 | 2368.491 ± 251.815 | 2551.321 ± 100.566 | 2496.488 ± 144.668 | $F_{(37,6)}=1.6172$; $p=0.1699$ |
| **Max Entropy (bits)** | 5.698 ± 0.155 [a,b] | 5.175 [a,b] | 5.216 ± 0.198 [b] | 5.987 ± 0.087 [a] | 5.720 ± 0.138 [a,b] | 5.603 ± 0.069 [a,b] | 5.874 ± 0.122 [a] | **$F_{(37,6)}=3.4304$; $p=0.0086$** |
| **Max Freq (Hz)** | 3308.523 ± 168.557 [b] | 3418.983 [a,b] | 3735.135 ± 199.557 [a,b] | 3874.213 ± 219.176 [a,b] | 4076.178 ± 210.031 [a,b] | 4213.241 ± 86.983 [a,b] | 4066.542 ± 78.735 [a] | **$F_{(37,6)}=2.7835$; $p=0.0246$** |
| **Max Power (dB)** | 60.635 ± 3.143 [c] | 58.289 [b,c] | 57.160 ± 2.844 [c] | 75.346 ± 2.370 [a,b] | 78.834 ± 4.876 [a,b] | 85.867 ± 1.621 [a] | 85.424 ± 1.305 [a] | **$F_{(37,6)}=17.0447$; $p<0.0001$** |
| **Min Entropy (bits)** | 1.550 ± 0.143 [a] | 2.027 [a] | 1.636 ± 0.189 [a] | 1.274 ± 0.019 [a] | 1.256 ± 0.009 [a] | 1.257 ± 0.013 [a] | 1.251 ± 0.006 [a] | **$F_{(37,6)}=3.2567$; $p=0.0113$** |
| **Peak Power (dB)** | 60.635 ± 3.143 [c] | 58.289 [b,c] | 57.160 ± 2.844 [c] | 75.346 ± 2.370 [a,b] | 78.834 ± 4.876 [a,b] | 85.867 ± 1.621 [a] | 85.424 ± 1.305 [a] | **$F_{(37,6)}=17.0047$; $p<0.0001$** |

Data presented as mean ± standard error. Letters denote statistically significant groups with post-hoc Tukey.
