## Supplemental Table for "Temporally Dissociated Neuronal Addition and Astrocyte Population Expansion Drive Regeneration of an Adult Sensorimotor Circuit": SI Table 6.pdf

SI Table 6. Highlights of spearman’s rank analyses with interpretation

| Variable | by Variable | Group (Variable) | Group (by Variable) | Spearman $\rho$ | Prob>$\lvert\rho\rvert$ | Interpretation |
| --- | --- | --- | --- | --- | --- | --- |
| HVC V | High Freq (Hz) | Brain volume | Song | 0.5096 | 0.0011 | Song length (delta time, highest frequency, peak power increases with HVC volume |
| HVC V | Peak Power (dB) | Brain volume | Song | 0.4995 | 0.0014 | |
| HVC V | Delta Time (s) | Brain volume | Song | 0.3693 | 0.0225 | |
| BrdU/Hu Density | Hu Density | Cytoarchitecture | Cytoarchitecture | 0.6583 | <0.0001 | Density of new neurons scales with total neuronal pool |
| BrdU/Vim Number | Vimentin Number | Cytoarchitecture | Cytoarchitecture | 0.5763 | <0.0001 | Number of new astrocytes scale with total astrocyte pool |
| Vimentin Density | Hu Density | Cytoarchitecture | Cytoarchitecture | 0.4519 | 0.0016 | Density of astrocytes scale with density of neurons |
| BrdU/Vim Number | Hu Number | Cytoarchitecture | Cytoarchitecture | 0.5270 | 0.0001 | Newly born astrocytes scale with new and mature neuronal pools |
| BrdU/Vim Number | BrdU/Hu Number | Cytoarchitecture | Cytoarchitecture | 0.4168 | 0.0049 | |
| Vimentin Number | High Freq (Hz) | Cytoarchitecture | Song | 0.5643 | 0.0041 | Song length (delta time, highest frequency, peak power) increases with astrocyte number, strength more than neurons |
| Vimentin Number | Peak Power (dB) | Cytoarchitecture | Song | 0.5348 | 0.0071 | |
| Vimentin Number | Delta Time (s) | Cytoarchitecture | Song | 0.4339 | 0.0341 | |
| Hu Number | High Freq (Hz) | Cytoarchitecture | Song | 0.4896 | 0.0152 | Song length (delta time, highest frequency, peak power) increases with neuron number, strength less than astrocytes |
| Hu Number | Delta Time (s) | Cytoarchitecture | Song | 0.4809 | 0.0174 | |
| Hu Number | Peak Power (dB) | Cytoarchitecture | Song | 0.4252 | 0.0383 | |
| Peak Power (dB) | Delta Time (s) | Song | Song | 0.6536 | <0.0001 | Song length (whistle, warble, three buzzes) characterized by delta time, highest frequency, peak power and aggregate entropy |
| High Freq (Hz) | Delta Time (s) | Song | Song | 0.5760 | <0.0001 | |
| Peak Power (dB) | High Freq (Hz) | Song | Song | 0.6895 | <0.0001 | |
| High Freq (Hz) | Agg Entropy (bits) | Song | Song | 0.3520 | 0.0206 | |
| Delta Time (s) | Agg Entropy (bits) | Song | Song | 0.3378 | 0.0267 | |
