## Supplemental Table for "Temporally Dissociated Neuronal Addition and Astrocyte Population Expansion Drive Regeneration of an Adult Sensorimotor Circuit": SI Table 7.pdf

SI Table 7. Raw data physiology, morphology, cytoarchitecture

| Bird Id | Hemisphere | Condition | BrdU Timing | Timing & Condition | Min age | T | HVC V | RA V | Tel V | HVC:Tel | Hu Counts | Hu Density | Hu Number |
|---|---|---|---|---|---|---|---|---|---|---|---|---|---|
| 2801 | L | 14D | 28D prior | 14D | 40 | 9015 | 0.54 | 0.1506 | 247 | 0.00218623 | 249 | 99600 | 53784 |
| 2828 | L | 14D | 28D prior | 14D | | 17625 | 0.404 | | 181 | 0.0022 | 260 | 104000 | 42016 |
| 2896 | L | 14D | 28D prior | 14D | | 30000 | 0.43815 | 0.1039 | 412 | 0.0011 | 457 | 182800 | 80093.82 |
| 2968 | R | 14D | 28D prior | 14D | | 6840 | 0.5256 | 0.22430281 | 242 | 0.0022 | 354 | 141600 | 74424.96 |
| 2979 | R | 14D | 28D prior | 14D | | 28215 | 0.2868 | | 418 | 0.0007 | | | |
| 3109 | R | 14D | 28D prior | 14D | 24 | | 0.349 | 0.2038 | 256 | 0.0014 | | | |
| 3190 | R | 14D | 28D prior | 14D | | 15525 | 0.59165827 | 0.29433394 | 244 | 0.0024 | 426 | 170400 | 100818.569 |
| 3227 | L | 14D | 28D prior | 14D | 24 | 20505 | 0.5850872 | | 257 | 0.0023 | 254 | 101600 | 59444.8595 |
| 3272 | L | 14D | 28D prior | 14D | | 30000 | 0.4133 | 0.13867166 | | | 494 | 197600 | 81668.08 |
| 3375 | R | 14D | 28D prior | 14D | 22 | 21900 | 0.5115 | | 245 | 0.0021 | 345 | 138000 | 70587 |
| 2286 | L | 1D | 28D prior | 1D | | | 0.3098 | 0.07748666 | 229 | 0.00135284 | | | |
| 2838 | R | 1D | 28D prior | 1D | | | 0.2154 | 0.18948804 | 270 | 0.0008 | | | |
| 2863 | R | 1D | 28D prior | 1D | 32 | 18135 | 0.3668 | 0.1337 | | | 293 | 117200 | 42988.96 |
| 3151 | | 1D | 28D prior | 1D | | 30000 | 0.35760554 | 0.1143919 | | | | | |
| 3179 | L | 1D | 28D prior | 1D | | 19395 | 0.28105 | 0.15933477 | 258 | 0.0011 | 229 | 91600 | 25744.18 |
| 3183 | R | 1D | 28D prior | 1D | | 8535 | 0.3142 | 0.17925382 | | | | | |
| 3185 | R | 1D | 28D prior | 1D | | 20805 | 0.274 | 0.14721828 | 452 | 0.0006 | 396 | 158400 | 43401.6 |
| 3253 | R | 1D | 28D prior | 1D | 80 | 30000 | 0.2366 | 0.0333 | 272 | 0.0009 | 281 | 112400 | 26593.84 |
| 3264 | L | 1D | 28D prior | 1D | 32 | 30000 | 0.3024 | 0.141 | | | 254 | 101600 | 30723.84 |
| 3332 | L | 1D | 28D prior | 1D | 22 | 13050 | 0.4270642 | 0.15421559 | 213 | 0.002005 | | | |
| 3353 | R | 1D | 28D prior | 1D | 22 | 30000 | 0.237 | 0.08089166 | 258 | 0.0009 | 347 | 138800 | 32895.6 |
| 3357 | L | 1D | 28D prior | 1D | 22 | 28560 | 0.1533 | 0.0857 | | | 293 | 117200 | 17966.76 |
| 3379 | R | 1D | 28D prior | 1D | 22 | 8760 | 0.30759873 | 0.16835 | 462 | 0.0004 | 229 | 91600 | 28176.0437 |
| 2683 | R | 21D | 28D prior | 21D | | 30000 | 0.34718918 | 0.0705 | 490 | 0.00070855 | 200 | 80000 | 27775.1344 |
| 2830 | R | 21D | 28D prior | 21D | 27 | 7260 | 0.5152 | 0.0766 | | | | | |
| 2911 | L | 21D | 28D prior | 21D | 32 | 30000 | 0.41892534 | 0.0748 | 248 | 0.00168922 | | | |
| 3054 | L | 21D | 28D prior | 21D | 27 | 18030 | 0.4645 | 0.1936 | 462 | 0.001 | 291 | 116400 | 54067.8 |
| 3124 | L | 21D | 28D prior | 21D | 24 | 11400 | 0.3882 | 0.1061 | 232 | 0.0017 | | | |
| 3131 | R | 21D | 28D prior | 21D | 24 | 5295 | 0.2580194 | 0.09721209 | 254 | 0.00101582 | 405 | 162000 | 41799.1428 |
| 3149 | R | 21D | 28D prior | 21D | | | 0.4186 | 0.19935228 | 256 | 0.0016 | 484 | 193600 | 81040.96 |
| 3283 | R | 21D | 28D prior | 21D | 32 | 30000 | 0.30881103 | 0.15521675 | 226 | 0.0014 | 255 | 102000 | 31498.7251 |
| 3284 (3204) | L | 21D | 28D prior | 21D | | 21225 | 0.3336 | 0.2427 | 424 | 0.0008 | | | |
| 3324 | L | 21D | 28D prior | 21D | | 13050 | 0.4632 | 0.281 | 245 | 0.0019 | 260 | 104000 | 48172.8 |
| 3387 | R | 21D | 28D prior | 21D | | 11895 | 0.4587 | 0.1115 | 249 | 0.0018 | 239 | 95600 | 43851.72 |
| 3620 | R | 28D | LDT7 | 28D LDT5 | | | 0.4604 | | | | | 76000 | 34990.4 |
| 3709 | L | 28D | LDT7 | 28D LDT5 | | | 0.4947 | | | | | 77600 | 38388.72 |
| 2724 | L | 28D | 28D prior | 28D | 38 | 30000 | 0.286878 | 0.194 | 509 | 0.00056361 | | | |
| 2922 | L | 28D | 28D prior | 28D | | 30000 | 0.3621 | 0.22259522 | 212 | 0.0017 | | | |
| 2926 | R | 28D | 28D prior | 28D | 36 | 28215 | 0.4511 | 0.1906 | 272 | 0.0017 | | | |
| 2959 | L | 28D | 28D prior | 28D | | 15105 | 0.5145 | 0.22842169 | 204 | 0.0025 | | | |
| 3093 | L | 28D | 28D prior | 28D | 36 | 30000 | | | | | | | |
| 3224 | R | 28D | 28D prior | 28D | | 5610 | 0.4407 | 0.1757 | 210 | 0.0021 | 230 | 92000 | 40544.4 |
| 3240 | R | 28D | 28D prior | 28D | 26 | 23580 | 0.4274 | 0.3061 | 234 | 0.0018 | | 97222.2222 | 41552.7778 |
| 3258 | L | 28D | 28D prior | 28D | | 2085 | 0.4427 | 0.2439 | 252 | 0.0018 | 274 | 109600 | 48519.92 |
| 3308 | Whole (R) | 28D | 28D prior | 28D | 29 | 29685 | 0.449 | | | | | | |
| 3310 | R | 28D | 28D prior | 28D | | 5685 | 0.3089 | 0.19978658 | | | 233 | 93200 | 28789.48 |
| 3319 | L | 28D | 28D prior | 28D | | 6720 | 0.3475 | 0.22295865 | 254 | 0.0014 | | | |
| 3354 | R | 28D | 28D prior | 28D | | 8535 | | | 390 | | | | |
| G0052 | R | 28D | LDT7 | 28D LDT5 | | | 0.3574 | | | | | 67600 | 24160.24 |
| G0073 | R | 28D | LDT7 | 28D LDT5 | | | 0.5713 | | | | | 68800 | 39305.44 |
| G0101 | R | 28D | LDT7 | 28D LDT5 | | | 0.4504 | | | | | 73600 | 33149.44 |
| G0106 | R | 28D | LDT7 | 28D LDT5 | | | 0.4943 | | | | | 71200 | 35194.16 |
| G0112 | R | 28D | LDT7 | 28D LDT5 | | | | | | | | 82000 | |
| G0135 | L | 28D | LDT7 | 28D LDT5 | | | 0.475 | | | | | 69200 | 32870 |
| G0149 | L | 28D | LDT7 | 28D LDT5 | | | 0.5774 | | | | | 81200 | 46884.88 |
| G0150 | L | 28D | LDT7 | 28D LDT5 | | | 0.3585 | | | | | 69600 | 24951.6 |
| 2823 | R | 2D | 28D prior | 2D | | 4095 | 0.39901481 | 0.17120623 | 466 | 0.0009 | 324 | 129600 | 51712.3187 |
| 3077 | L | 2D | 28D prior | 2D | | 30000 | 0.26635 | 0.17686982 | 216 | 0.0012 | 290 | 116000 | 30896.6 |
| 3135 | R | 2D | 28D prior | 2D | 26 | 21678 | 0.2602 | 0.0773 | 252 | 0.001 | | | |
| 3196 | R | 2D | 28D prior | 2D | 32 | 30000 | 0.23450331 | 0.28825079 | 254 | 0.0009 | 215 | 86000 | 20167.2847 |
| 3241 | L | 2D | 28D prior | 2D | 30 | 30000 | 0.2844 | 0.1659 | 256 | 0.0011 | | 157986.111 | 44931.25 |
| 3247 | L | 2D | 28D prior | 2D | 32 | 19815 | | | 438 | | | 60000 | |
| 3289 | L | 2D | 28D prior | 2D | | 30000 | 0.19515 | 0.15169825 | 238 | 0.0008 | | 157986.111 | 30830.9896 |
| 3305 | L | 2D | 28D prior | 2D | 32 | 30000 | 0.1999 | 0.1052 | | | | | |
| 3322 | R | 2D | 28D prior | 2D | 22 | | 0.63169562 | 0.0762 | 254 | 0.00248699 | | 65200 | 41186.5544 |
| 3331 | R | 2D | 28D prior | 2D | | 30000 | 0.3003 | | 504 | 0.0006 | | 64000 | 19219.2 |
| 3358 | L | 2D | 28D prior | 2D | 22 | 30000 | 0.56517404 | 0.0785 | 452 | 0.00125039 | 259 | 103600 | 58552.0305 |
| 3276 | R | 4D | 28D prior | 4D | | 28215 | 0.28 | | 382 | 0.0007 | | | |
| 2942 | L | 4D | 28D prior | 4D | | 30000 | 0.35045432 | 0.1570308 | 216 | 0.00162247 | 339 | 135600 | 25472.46 |
| 2960 | R | 4D | 28D prior | 4D | | 30000 | 0.30112362 | 0.23596212 | 223 | 0.0014 | | | |
| 3067 | R | 4D | 28D prior | 4D | 24 | 30000 | 0.1605 | 0.0844 | 236 | 0.00068008 | 226 | 90400 | |
| 3167 | L | 4D | 28D prior | 4D | 24 | 30000 | 0.318 | 0.1256 | 247 | 0.0013 | 211 | 84400 | 26839.2 |
| 3230 | R | 4D | 28D prior | 4D | 32 | 25740 | | | | | | | |
| 3273 | L | 4D | 28D prior | 4D | 32 | 8115 | 0.2545 | 0.151 | 252 | 0.001 | | | |
| 3339 | L | 4D | 28D prior | 4D | | 30000 | 0.3411 | 0.11379008 | | | 268 | 107200 | 36565.92 |
| 3342 | L | 4D | 28D prior | 4D | 22 | 30000 | 0.2169 | 0.0987 | 272 | 0.0008 | 214 | 85600 | 18566.64 |
| 3389 | R | 4D | 28D prior | 4D | 22 | 30000 | 0.25955 | 0.1361 | | | 216 | 86400 | 22425.12 |
| 2820 | L | 7D | 28D prior | 7D | | 30000 | 0.2918 | | 197 | 0.0015 | | | |
| 2829 | R | 7D | 28D prior | 7D | 40 | 14595 | 0.6076 | 0.1930492 | 254 | 0.0024 | 242 | 96800 | 58815.68 |
| 2835 | L | 7D | 28D prior | 7D | 30 | 30000 | 0.3254 | 0.19682095 | | | | 74652.7778 | 24292.0139 |
| 2897 | R | 7D | 28D prior | 7D | | 30000 | 0.2325 | 0.23341685 | 272 | 0.0009 | 253 | 101200 | 23529 |
| 2898 | L | 7D | 28D prior | 7D | 24 | 30000 | | | | | | | |
| 2924 | L | 7D | 28D prior | 7D | | 30000 | 0.2537 | 0.14329414 | 235 | 0.0011 | 257 | 102800 | 26080.36 |
| 2927 | R | 7D | 28D prior | 7D | | 10560 | | | 202 | | | 57200 | |
| 2970 | L | 7D | 28D prior | 7D | 40 | 30000 | 0.50055 | 0.1451 | 252 | 0.002 | 193 | 77200 | 38642.46 |
| 3269 | R | 7D | 28D prior | 7D | | 30000 | 0.3152 | 0.18169175 | 225 | 0.0014 | | 54000 | 17020.8 |
| 3361 | L | 7D | 28D prior | 7D | | 8535 | 0.3373 | 0.23606645 | 260 | 0.0013 | 347 | 138800 | 46817.24 |
| 2626 | L | SD | 28D prior | SD | 36 | 965 | 0.3572 | 0.1815 | 262 | 0.00136336 | 279 | 111600 | 39863.52 |
| 2650 (2560) | Whole (L) | SD | 28D prior | SD | 41 | 169 | 0.29709303 | 0.14099159 | 232 | 0.00128057 | 276 | 110400 | 29587.2 |
| 2793 | L | SD | 28D prior | SD | | 784 | 0.1509 | | 418 | 0.000361 | | | |
| 2977 | R | SD | 28D prior | SD | 36 | 299 | 0.1299 | 0.0698 | 236 | 0.0006 | | | |
| 3100 | L | SD | 28D prior | SD | | 634 | 0.349 | 0.2038 | 251 | 0.0014 | 277 | 110800 | 38669.2 |
| 3140 | L | SD | 28D prior | SD | | 291 | 0.208 | 0.1288035 | 174 | 0.0012 | | | |
| 3154 | L | SD | 28D prior | SD | 38 | 253 | 0.48931899 | 0.12273074 | | | | | |
| 3159 | R | SD | 28D prior | SD | | 240 | 0.1433 | | 237 | 0.0006 | | | |
| 3175 | R | SD | 28D prior | SD | 38 | 253 | 0.2447 | 0.0835 | | | 355 | 142000 | 34747.4 |
| 3312 | R | SD | 28D prior | SD | 22 | 184 | 0.1804 | 0.1351 | | | 248 | 99200 | 17895.68 |
| 3316 | R | SD | 28D prior | SD | | 403 | 0.2067 | | 256 | 0.0008 | | | |
| 3349 | L | SD | 28D prior | SD | 22 | 115 | 0.21905 | 0.0637 | 228 | 0.001 | 244 | 97600 | 21379.28 |

| Bird Id | BrdU/Hu Counts | BrdU/Hu Density | BrdU/Hu Number | Vimentin Counts | Vimentin Density | Vimentin Number | Vim/BrdU Counts | Vim/BrdU Density | Vim/BrdU Number | EdU VZ | New Astrocytes to New Neuron Number | Total Astrocytes to Neurons |
|---|---|---|---|---|---|---|---|---|---|---|---|---|
| 2801 | 124 | 49600 | 26784 | | | | 22 | 8800 | 4752 | 405 | 0.18 | |
| 2828 | 154 | 61600 | 24886.4 | 277.5 | 111000 | 44844 | 45 | 18000 | 7272 | | 0.29 | 1.07 |
| 2896 | 246 | 98400 | 43113.96 | 435 | 174000 | 76238.1 | 54 | 21600 | 9464.04 | 627 | 0.22 | 0.95 |
| 2968 | 71 | 28400 | 14927.04 | 298 | 119200 | 62651.52 | 31 | 12400 | 6517.44 | 366 | 0.44 | 0.84 |
| 2979 | | | | 289 | 115600 | 33154.08 | 24 | 9600 | 2753.28 | | | |
| 3109 | | | | | | | | | | 324 | | |
| 3190 | 261 | 104400 | 61769.1234 | 279 | 111600 | 66029.0629 | 23 | 9200 | 5443.25608 | 1143 | 0.09 | 0.65 |
| 3227 | 124 | 49600 | 29020.3251 | 242 | 96800 | 56636 | 24 | 9600 | 5616.83712 | 196.5 | 0.19 | 0.95 |
| 3272 | 248 | 99200 | 40999.36 | 251 | 100400 | 41495 | 37 | 14800 | 6116.84 | 942 | 0.15 | 0.51 |
| 3375 | 214 | 85600 | 43784.4 | 292 | 116800 | 59743 | 45 | 18000 | 9207 | | 0.21 | 0.85 |
| 2286 | | | | 248 | 99200 | 30732 | 22 | 8800 | 2726.24 | 579 | | |
| 2838 | | | | 225 | 90000 | 19386 | 60 | 24000 | 5169.6 | | | |
| 2863 | 117 | 46800 | 17166.24 | | | | | | | | | |
| 3151 | | | | | | | | | | 900 | | |
| 3179 | 191 | 76400 | 21472.22 | | | | 26 | 10400 | 2922.92 | | 0.14 | |
| 3183 | | | | | | | | | | | | |
| 3185 | 206 | 82400 | 22577.6 | 232 | 92800 | 25427 | 38 | 15200 | 4164.8 | | 0.18 | 0.59 |
| 3253 | 162 | 64800 | 15331.68 | 264 | 105600 | 24985 | | | | | | 0.94 |
| 3264 | 121 | 48400 | 14636.16 | | | | | | | | | |
| 3332 | | | | | | | | | | 360 | | |
| 3353 | 186 | 74400 | 17632.8 | 338 | 135200 | 32042 | | | | 156 | | 0.97 |
| 3357 | 148 | 59200 | 9075.36 | 235 | 94000 | 14410 | 28 | 11200 | 1716.96 | 894 | 0.19 | 0.80 |
| 3379 | 107 | 42800 | 13165.2256 | 289 | 115600 | 35558.4132 | 39 | 15600 | 4798.54019 | 501 | 0.36 | 1.26 |
| 2683 | 189 | 75600 | 26247.502 | 336 | 134400 | 46662.2258 | 26.6 | 10640 | 3694.09288 | 326 | 0.14 | 1.68 |
| 2830 | | | | | | | | | | | | |
| 2911 | | | | 253 | 101200 | 42395.2444 | 34 | 13600 | 5697.38462 | 360 | | |
| 3054 | 128 | 51200 | 23782.4 | 342 | 136800 | 63543.6 | 65 | 26000 | 12077 | 318.5 | 0.51 | 1.18 |
| 3124 | | | | 219 | 87600 | 34006 | 30 | 12000 | 4658.4 | 198 | | |
| 3131 | 160 | 64000 | 16513.2416 | 316.5 | 126600 | 32665.256 | 54 | 21600 | 5573.21904 | 396 | 0.34 | 0.78 |
| 3149 | 276 | 110400 | 46213.44 | 330 | 132000 | 55255.2 | 30.5 | 12200 | 5106.92 | | 0.11 | 0.68 |
| 3283 | 69 | 27600 | 8523.18443 | 234.5 | 93800 | 28966.4746 | 17.5 | 7000 | 2161.67721 | 242 | 0.25 | 0.92 |
| 3284 (3204) | | | | | | | | | | 1146 | | |
| 3324 | 138 | 55200 | 25568.64 | | | | 16 | 6400 | 2964.48 | 612 | 0.12 | |
| 3387 | 113 | 45200 | 20733.24 | | | | 26 | 10400 | 4770.48 | | 0.23 | |
| 3620 | 60 | 24000 | 11049.6 | | | | 44 | 17600 | 8103.04 | 1308 | 0.73 | |
| 3709 | 44 | 17600 | 8706.72 | | 69068 | 34168 | 24 | 9600 | 4749.12 | | 0.55 | 0.89 |
| 2724 | 64 | 25600 | 7344.0768 | | | | | | | 577 | | |
| 2922 | | | | | | | 21 | 8400 | 3041.64 | 450 | | |
| 2926 | | | | 245 | 98000 | 44208 | | | | 342 | | |
| 2959 | | | | | | | 28 | 11200 | 5762.4 | | | |
| 3093 | 40 | 16000 | | | | | | | | | | |
| 3224 | 40 | 16000 | 7051.2 | | | | | | | | | |
| 3240 | 44 | 17600 | 7522.24 | 236 | 94400 | 40347 | | | | 564 | | 0.97 |
| 3258 | 113 | 45200 | 20010.04 | | | | 19 | 7600 | 3364.52 | | 0.17 | |
| 3308 | | | | 271 | 108400 | 48671.6 | 25 | 10000 | 4490 | 306 | | |
| 3310 | 56 | 22400 | 6919.36 | 234 | 93600 | 28913 | | | | | | 1.00 |
| 3319 | | | | 277 | 110800 | 34226.12 | 26 | 10400 | 3614 | | | |
| 3354 | | | | | | | 21 | 8400 | | | | |
| G0052 | 58 | 23200 | 8291.68 | | | | | | | 177 | | |
| G0073 | 83 | 33200 | 18967.16 | | 70800 | 40448 | 58 | 23200 | 13254.16 | 251 | 0.70 | 1.03 |
| G0101 | 65 | 26000 | 11710.4 | | 54000 | | 40 | 16000 | 7206.4 | 488 | 0.62 | |
| G0106 | 126 | 50400 | 24912.72 | | 80000 | 39544 | 64 | 25600 | 12654.08 | 436 | 0.51 | 1.12 |
| G0112 | | | | | 79000 | | 61 | 24400 | | | | |
| G0135 | 73 | 29200 | 13870 | | 77600 | 36379 | 72 | 28800 | 13680 | 416 | 0.99 | 1.11 |
| G0149 | 64 | 25600 | 14781.44 | | 65800 | 37993 | 57 | 22800 | 13164.72 | 126 | 0.89 | 0.81 |
| G0150 | 36 | 14400 | 5162.4 | | 54400 | | 30 | 12000 | 4302 | | 0.83 | |
| 2823 | 123 | 49200 | 19631.5284 | 219 | 87600 | 34954 | 38 | 15200 | 6065.02504 | 105 | 0.31 | 0.68 |
| 3077 | 97 | 38800 | 10334.38 | 209 | 83600 | 22267 | 30 | 12000 | 3196.2 | | 0.31 | 0.72 |
| 3135 | | | | | | | | | | 306 | | |
| 3196 | 107 | 42800 | 10036.7417 | | | | | | | | | |
| 3241 | 42 | 16800 | 4777.92 | 389 | 155600 | 44252.64 | 16 | 6400 | 1820.16 | | 0.38 | 0.98 |
| 3247 | | | | 352.5 | 141000 | | 30.5 | 12200 | | 265.5 | | |
| 3289 | | | | | | | 39 | 15600 | 3044.34 | 307 | | |
| 3305 | | | | 231 | 92400 | 18471 | 66 | 26400 | 5277.36 | | | |
| 3322 | | | | | | | 23 | 9200 | 5811.5997 | 558 | | |
| 3331 | | | | | | | 26 | 10400 | 3123.12 | 276 | | |
| 3358 | 124 | 49600 | 28032.6324 | 162 | 64800 | 36623.2778 | 17.5 | 7000 | 3956.21828 | 936 | 0.14 | 0.63 |
| 3276 | | | | 251 | 100400 | 28112 | 28 | 11200 | 3136 | 1212 | | |
| 2942 | 172 | 68800 | 24111.2572 | 280 | 112000 | 21039 | | | | 504 | | 0.83 |
| 2960 | | | | 291 | 116400 | 35050.7894 | 30 | 12000 | 3613.48344 | | | |
| 3067 | 112 | 44800 | 7190.4 | | | | | | | 438 | | |
| 3167 | 81 | 32400 | 10303.2 | 211 | 84400 | 26839 | | | | 258 | | 1.00 |
| 3230 | | | | | | | | | | 205.5 | | |
| 3273 | | | | | | | 32 | 12800 | 3257.6 | 660 | | |
| 3339 | 163 | 65200 | 22239.72 | | | | 49 | 19600 | 6685.56 | | 0.30 | |
| 3342 | 115 | 46000 | 9977.4 | | | | 22 | 8800 | 1908.72 | 1272 | 0.19 | |
| 3389 | 91 | 36400 | 9447.62 | 232 | 92800 | 24086 | 20 | 8000 | 2076.4 | 259.5 | 0.22 | 1.07 |
| 2820 | | | | 232 | 92800 | 27079.04 | 53 | 21200 | 6186.16 | | | |
| 2829 | 114 | 45600 | 27706.56 | 188 | 75200 | 45692 | 38 | 15200 | 9235.52 | | 0.33 | 0.78 |
| 2835 | 100 | 40000 | 13016 | | | | | | | 168 | | |
| 2897 | 119 | 47600 | 11067 | 270 | 108000 | 25110 | 35 | 14000 | 3255 | 877 | 0.29 | 1.07 |
| 2898 | | | | | | | | | | | | |
| 2924 | 114 | 45600 | 11568.72 | 245 | 98000 | 24863 | 38 | 15200 | 3856.24 | | 0.33 | 0.95 |
| 2927 | | | | | | | | | | 738 | | |
| 2970 | 34 | 13600 | 6807.48 | 209 | 83600 | 41846 | 20 | 8000 | 4004.4 | | 0.59 | 1.08 |
| 3269 | | | | 326 | 130400 | 41102 | 24 | 9600 | 3025.92 | 258 | | 2.41 |
| 3361 | 187 | 74800 | 25230.04 | 217 | 86800 | 29278 | 22 | 8800 | 2968.24 | 594 | 0.12 | 0.63 |
| 2626 | 133 | 53200 | 19003.04 | 271 | 108400 | 38720 | 21 | 8400 | 3000.48 | | 0.16 | 0.97 |
| 2650 (2560) | 134 | 53600 | 15924.1861 | | | | 23 | 9200 | 2733.25583 | 344 | 0.17 | |
| 2793 | | | | | | | 34 | 13600 | 2052.24 | | | |
| 2977 | | | | | | | | | | 210 | | |
| 3100 | 139 | 55600 | 19404.4 | 179 | 71600 | 24988 | 28 | 11200 | 3908.8 | 1080 | 0.20 | 0.65 |
| 3140 | | | | 244 | 97600 | 20301 | | | | | | |
| 3154 | | | | | | | | | | | | |
| 3159 | | | | 198 | 79200 | 11349 | 29 | 11600 | 1662.28 | | | |
| 3175 | 186 | 74400 | 18205.68 | 230 | 92000 | 22512 | | | | 372 | | 0.65 |
| 3312 | 112 | 44800 | 8081.92 | 242 | 96800 | 17463 | 22 | 8800 | 1587.52 | 333 | 0.20 | 0.98 |
| 3316 | | | | 282 | 112800 | 23316 | 18 | 7200 | 1488.24 | | | |
| 3349 | 98 | 39200 | 8586.76 | 255 | 102000 | 22343 | | | | 429 | | 1.05 |
